# Linking Morphology and Environment in Calanoid Copepods across the Northeast Pacific

**DOI:** 10.64898/2026.12.11.772872

**Authors:** Rocio B. Rodriguez-Perez, Amy E. Maas, Sakina-Dorothée Ayata, Leocadio Blanco-Bercial

**Author notes:** Arizona State University, Tempe, AZ, US 85287.

## Abstract

Calanoid copepods occupy diverse vertical habitats and play central roles in pelagic food webs and the biological carbon pump. Environmental conditions can shape morphological traits and behavior, influencing community structure throughout the water column. In the North Pacific, gradients in temperature, oxygen, salinity, and productivity provide contrasting settings for examining these relationships. We combined image-derived morphological measurements with day–night sampling through the upper 1,000 m across subarctic, transition, and subtropical regions to examine vertical distribution and behavior. Six morphological clusters (morphotypes) were identified using k-means clustering and described using multivariate analyses. Morphotypes differed mainly in body size and transparency, with larger forms more abundant in subarctic waters and smaller forms dominating toward the subtropics. Residents dominated all regions, although migrators were most common in transition waters. Larger and darker morphotypes generally occupied deeper daytime habitats, while darker forms often migrated farther than transparent forms of similar size. The environmental variables explained 4.79–14.27% of daytime morphological variation, with oxygen contributing most in subarctic and transition waters and salinity in subtropical waters. Small and medium transparent morphotypes shifted toward shallower daytime habitats and reduced migration toward the subtropics, whereas small and medium dark morphotypes showed consistent migration but greater regional variation in morphology. Large morphotypes retained similar morphology but migrated farther in transition waters. Despite regional shifts in community structure, groups defined by multiple morphological traits showed recurring patterns across regions. Because behavior was not used to define these groups, these patterns support the ecological relevance of trait-based approaches.

## Introduction

Copepods are the most abundant metazoans in the ocean, dominating mesozooplankton biomass, and through their grazing on phytoplankton and microzooplankton they strongly influence primary production and nutrient cycles; in turn, they are a primary food source for fish larvae and higher predators (Turner, 2004). Within the Copepoda subclass, the order Calanoida provides a valuable comparative framework for studying vertical behavior because it includes both migratory and resident (non-migratory) species, while reducing the confounding effects of deep phylogenetic divergence. As many calanoid species are relatively closely related, comparisons among them can help isolate how particular traits constrain or enable vertical movement (Sugier et al., 2025). At the same time, calanoids are far from uniform, showing substantial variation in body size, lipid storage, sensory and swimming capacities, feeding strategies, and overall morphology, reflecting their diversification across a large range of marine environments (Kiørboe, 2011; Lee et al., 2006). Together, this shared evolutionary background and broad functional variation make them a relevant group for examining whether morphological differences are linked to specific vertical strategies.

Diel vertical migration (DVM) is a globally widespread behavioral phenomenon in marine and freshwater ecosystems, in which zooplankton ascend toward surface waters at night and descend to deeper layers during the day. This daily movement represents one of the largest animal migrations on Earth in terms of biomass and has major implications for pelagic ecosystem structure and biogeochemical cycling (Hays, 2003). By redistributing organic matter and metabolites over the diel cycle, migratory communities actively connect surface production to mesopelagic processes and contribute to the biological carbon pump through respiration, excretion, and egestion at depth (Clements et al., 2025; Steinberg et al., 2000). Although quantification remains challenging, a growing body of work indicates that active transport by migrating zooplankton can rival or complement passive sinking fluxes in some regions and seasons, underscoring the importance of understanding when and why organisms migrate (Isla et al., 2015; Steinberg & Landry, 2017). Explaining this behavior, however, requires moving beyond its ecosystem consequences to consider the selective pressures that shape who migrates, when, and to what depth.

Among the many hypotheses advanced to explain the adaptive value of DVM, the predator-avoidance hypothesis remains the most widely supported: by remaining at depth during daylight, when visual predators are most efficient, and exploiting surface resources under the cover of darkness, zooplankton reduce their risk of encounter and capture (Bandara et al., 2021). Yet DVM is far from uniform. The timing of ascent and descent, the amplitude of vertical migration, and the daytime refuge depth vary widely among taxa, across ontogenetic stages, and even within species. Moreover, not all zooplankton migrate. In many pelagic systems, migratory forms coexist with resident taxa that remain within a relatively restricted depth range, showing that vertical movement is only one of several possible strategies for balancing predation risk, resource acquisition, and physiological constraints. Understanding why some organisms migrate while others remain resident is therefore essential for explaining variation in vertical behavior and its impact in biogeochemical cycles.

In this context, morphological traits provide a promising basis for understanding variation in community structure. These traits describe individual physical characteristics, such as body size, shape, transparency, and structural complexity, that can influence organismal performance and fitness. They can be quantified from images without requiring prior taxonomic identification or behavioral information, offering an efficient, agnostic approach with potential for scalable prediction (Ohman, 2019; Orenstein et al., 2022). Different combinations of these traits capture variation in body form that may influence how zooplankton move, feed, and respond to environmental pressures, thereby shaping their ecological roles and distribution in the water column. Body size has long been considered a primary determinant of migration depth, but other morphological traits likely play important roles as well (Hays et al., 1994; Ohman & Romagnan, 2016). For example, transparency can reduce visual detectability and potentially allow certain species to remain closer to the surface during daylight hours (Barth et al., 2023), with implications for the ocean carbon export (Perhirin et al., 2024). Likewise, body shape and surface properties can affect sinking rates, hydrodynamic drag, and the energetic cost of vertical movement (Kiørboe, 2013). Recent global analyses further show that functional trait distributions vary across environmental and biogeographic gradients and are linked to ecological strategies such as feeding mode and reproductive investment (Benedetti et al., 2023; Brun et al., 2016). A trait-informed understanding that distinguishes intrinsic predispositions from environmental forcing could improve how we scale observations across space and time and how we incorporate zooplankton behavior into biogeochemical and ecosystem models. Still, traits do not operate in isolation, and their ecological significance depends on the environmental context in which organisms live.

Environmental factors vary markedly across depth and latitude in the North Pacific, and these gradients are expected to influence copepod distribution, physiology, and behavior (Matthews & Blanco-Bercial, 2023). For example, low oxygen concentrations at midwater depths can limit vertical range, while high surface temperatures can increase metabolic rates and thus alter feeding strategies and habitat selection (Ikeda, 1985; Wishner et al., 2020). Copepods living in colder subarctic regions may face different selective pressures on vertical distribution and migration compared to those inhabiting warmer subtropical gyres. In addition, planktonic communities in subarctic regions exhibit stronger seasonality and higher mesozooplankton biomass, whereas subtropical communities are lower in biomass and more tightly coupled to surface production, indicating region-specific controls on abundance and vertical behavior (Kitamura et al., 2016). There is still limited understanding of how environmental differences interact with morphological variation to shape the vertical distribution of mesozooplankton communities across this large-scale gradient. Addressing this gap requires an approach that considers both intrinsic trait variation and extrinsic environmental structure simultaneously.

In this study, we aim to disentangle the relative contributions of morphological traits and environmental gradients in structuring the vertical behavior of calanoid copepods across the North Pacific, thereby testing whether intrinsic features or extrinsic conditions are the dominant drivers of migration patterns. To this end, we bring a trait-based approach to morphological characteristics derived from zooplankton imaging and interpret them in the context of environmental profiles of temperature, oxygen, salinity and productivity along vertical gradients and across subarctic, temperate, and subtropical regions.

## Materials and methods

### Hydrography

Samples were collected in September 2012 across the Northeast Pacific (35°N–50°N) as part of the OAPS project (NSF Ocean Acidification Project; OCE-1041068). The sampling transects crossed three major oceanographic regimes: the Eastern Pacific Subarctic Gyre (PSAE), the North Pacific Polar Front (NPPF), and the northern boundary of the North Pacific Subtropical Gyre (NPSG). An instrument package containing a Conductivity-Temperature-Depth profiler (CTD, Seabird SBE-9), with additional sensors, was deployed at each station. This CTD directly measured the conductivity (S m-1), temperature (°C), pressure (db), dissolved oxygen concentration (μmol kg⁻¹) and fluorescence (transformed into chlorophyll a concentration, Chl-a mg m−3). Salinity (PSU) was calculated from conductivity, depth (m) was calculated from pressure, and density (sigma-theta; kg m-3) from temperature, conductivity, and depth. CTD profiles were processed by averaging the raw sensor reads into 1 m depth bins.

### Zooplankton sampling

Zooplankton were collected with a 1-m² Multiple Opening/Closing Net and Environmental Sensing System (MOCNESS; Wiebe et al., 1985) fitted with 150-µm mesh nets, sampling from 1000 m to the surface. The MOCNESS was deployed during the mid-day and mid-night, and eight distinct depth layers were set to facilitate comparison across profiles. After retrieval, each sample was split using a motoda splitter, and half of the sample was preserved in 95% undenatured ethanol while the remainder was preserved in 4% buffered formalin in seawater. Ethanol was changed after 24h. Cruise metadata and logs are available at BCO-DMO project https://www.bco-dmo.org/project/2154.

### Zooplankton image analysis

To characterize the zooplankton community, a representative fraction of the formalin-preserved samples from each net was imaged with a ZooSCAN ver. 3. Scanning was performed at two resolutions, with some samples processed at 4,800 dpi and others at 2,400 dpi (Supplementary Table S1) since the 4,800 dpi resolution was discovered to not improve the image analyses pipeline (Gorsky et al., 2010; Picheral et al., 2022; Vandromme et al., 2012). Following standard ZooSCAN procedures (Jalabert et al., 2024), samples were processed into three groups based on size to ensure appropriate representation across all size classes. Organisms larger than 2 cm were manually picked and scanned separately. The remaining sample was passed through a 1 mm mesh sieve, with each resulting size fraction (above and below 1 mm) scanned individually to achieve a minimum of 1,500 specimens per category, or the whole size class if below 1,500 individuals. This process typically resulted in five ZooSCAN scans per sample: one for organisms larger than 2 cm and two (scans a and b) for each of the two sieved size fractions to achieve the 1500 particles per category. The ZooProcess software (Gorsky et al., 2010) was utilized to generate vignettes (containing one individual particle each) and calculate morphological variables for each zooplankton individual. These individual images, along with their metadata and morphological descriptors, were uploaded to the EcoTaxa web application (Picheral et al., 2017; https://ecotaxa.obs-vlfr.fr/, project ‘Gradients_v2 [5421]’) An initial automatic taxonomic classification was performed in EcoTaxa using a random forest model trained on a generated training set. Following this machine-assisted validation, a human expert validated the results to ensure their accuracy. Several iterations of the classification procedure were run, building upon the identified individuals. A total of 77,164 images corresponding to the order Calanoida were included in this analysis.

### Ecological Metrics

To quantify the zooplankton community structure, key ecological metrics were derived from image-based analyses. In this study, organismal density (*d*) was defined as the estimated number of organisms per unit volume, adjusted for the subsampling process.

It was calculated as:

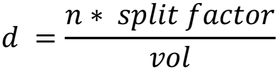

where, *n* represents the number of organisms within a specific measurement, *split factor* accounts for how many times the sample was divided before processing, and *vol* (m³) is the total volume filtered during the net tow.

Abundance (A) was defined as the estimated total number of organisms per unit area, considering the depth range over which the organisms were collected. It was calculated as:

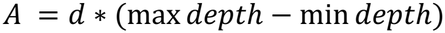

where, *A* (ind m^-^²) represents the estimated total number of organisms per square meter (abundance), *d* (ind m^-^³) is the density (per unit of volume), max *dept*ℎ (m) is the maximum depth of the sampled range, min *dept*ℎ (m) is the minimum depth of the sampled range.

### Morphological clustering Analysis

We selected 43 morphological descriptors for subsequent analyses from an initial set of 64 (Supplementary table S2) by excluding descriptors that do not directly describe the organism (e.g., those related to image position or bounding-box geometry). The retained variables capture key aspects of individual shape, size, transparency, and complexity, providing a comprehensive characterization of morphological diversity. All selected variables were then Yeo–Johnson transformed to better approximate a normal distribution and reduce skewness, and the transformed values were used in all subsequent analyses. To identify an appropriate number of morphological clusters, we evaluated K-means solutions ranging from *k* = 2 to *k* = 10. Because the preferred number of clusters can depend on the descriptors included, we repeated this evaluation 1,000 times. In each iteration, we randomly selected 20 of the 43 descriptors, five each representing size, transparency, shape, and complexity, and calculated the mean silhouette width for every value of *k*. We then examined how frequently each value of *k* appeared as a local maximum in the silhouette profiles and selected *k*=6 as a recurrent higher-order solution.

### Multivariate analysis

A Principal Component Analysis (PCA) was constructed to summarize the overall morphological variability within the zooplankton community and to identify the main axes of variation. An abundance-weighted PCA was performed on the transformed morphological descriptors using the full dataset, and the resulting ordination was subsequently visualized per region to highlight spatial differences in trait distributions. Abundance weighting was implemented by multiplying each observation’s vector of standardized morphological descriptors by the square root of its abundance prior to running the PCA, thereby giving more influence in the ordination to objects with higher abundances. The number of significant axes retained was determined using the Kaiser–Guttman criterion, with only components exceeding the mean eigenvalue considered for further analysis.

To assess how environmental gradients influence the morphological variability of calanoid copepods, we then conducted a redundancy analysis (RDA; (Legendre & Legendre, 2012) using a response matrix of Yeo–Johnson-transformed morphological traits and four standardized environmental predictors: temperature, salinity, dissolved oxygen, and fluorescence. The proportion of variance in morphological traits explained by the environmental variables was partitioned into constrained (explained) and unconstrained (residual) components. Statistical significance of the full model and of individual predictors was evaluated using permutation tests with 999 iterations. To capture region-specific responses, the RDA was performed separately for each of the three oceanographic regions, allowing us to examine how environmental drivers structure morphological variation within each environmental context. To further understand the role of DVM in shaping the community, we performed RDAs on both day and night datasets separately (to better assess the influence of DVM), as well as jointly in a combined analysis.

The resulting RDA space, referred to as the constrained morphospace, provided a structured representation of the morphological continuum within the zooplankton community. To facilitate the visualization, representative zooplankton images were mapped onto their corresponding locations in the morphospace. For each pair of RDA axes, a grid was defined, and multiple images were randomly selected and superimposed at each grid point to illustrate characteristic morphotypes.

### Vertical Distribution and behavior

Weighted mean depth (WMD) was calculated to summarize the vertical distribution of organisms across the water column. WMD is the abundance-weighted average depth of occurrence across sampled depth strata.

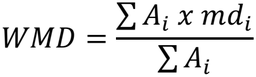

Where *A* is abundance (ind m^-2^), and *md* is the midpoint depth determined as the average of the upper and lower boundaries of the sampling depth interval (*i*). This approach ensures that depth layers with higher organism densities contribute proportionally more to the overall depth estimate. However, since it is a mean value, in non-unimodal or broadly distributed populations the obtained value may not coincide with the depth of maximum concentration and can even fall at a depth where no individuals were observed. WMD was calculated separately for each morphological cluster, day/night period and region to examine differences in vertical positioning across organismal groups.

Mean Diel Vertical Migration (DVM) amplitude describes the extent to which organisms move vertically in the water column between day and night. To quantify this movement, the weighted mean depth (WMD) was calculated separately for daytime and nighttime observations. Mean DVM amplitude was then determined as the difference between the mean WMD during the day and the mean WMD at night. A positive mean DVM amplitude indicates that organisms migrate to shallower depths at night, while a negative value suggests that they remain deeper at night (reverse DVM).

The uncertainty around weighted mean depth (WMD) was estimated as an approximate 95% confidence interval around the abundance-weighted mean depth. For each cluster, region, and day/night period, WMD was first calculated as the abundance-weighted mean depth. Weighted variance was then calculated as the abundance-weighted squared deviation of each sampled depth from the WMD, divided by total abundance minus one. The weighted standard deviation was obtained as the square root of this variance, and the weighted standard error was calculated by dividing the weighted standard deviation by the square root of the number of depth strata with positive abundance. The WMD confidence interval was then calculated as WMD ± 1.96 × weighted standard error. Therefore, these bounds represent uncertainty around the estimated mean depth, rather than the 5th–95th percentile range of the vertical abundance distribution. The uncertainty in mean DVM amplitude was estimated by propagating the daytime and nighttime WMD standard errors. Specifically, the standard error of DVM amplitude was calculated as the square root of the sum of squared daytime and nighttime WMD standard errors, and the approximate 95% confidence interval around DVM amplitude was calculated as DVM ± 1.96 × propagated standard error.

### Morphotype similarity and environmental effects

A further evaluation was conducted to assess whether regional differences in vertical distribution and migration were influenced by shifts in morphology and/or differences in the environmental relationships of clusters across regions. For each Cluster × Region combination, we calculated the abundance-weighted mean of each morphological descriptor to obtain a centroid. We compared these centroids using Pearson correlations to assess morphological similarity within and across regions. We then performed a separate RDA for each cluster in each region, using only daytime observations because daytime distributions may better reflect local physiological and environmental constraints. Each model used weighted morphological descriptors as response variables and standardized temperature, salinity, dissolved oxygen, and fluorescence as predictors. For each Cluster × Region combination, we used 999 permutations to assess the significance of the full RDA model and each environmental predictor. We used adjusted R² to measure the overall explanatory strength of the full model and separate single-predictor RDAs to compare the marginal explanatory strength of each environmental variable.

### Summary of Numerical Tools

All statistical analyses were conducted in R 4.5.0 (R Core Team, 2016). Data import and manipulation used *readr* (Wickham et al., 2017), *dplyr*, and *tidyr* (Wickham & Wickham, 2017). Environmental variables were standardized with *vegan* (*decostand*; Oksanen et al., 2007), and morphological descriptors were normalized using the Yeo–Johnson transformation implemented in *bestNormalize* (Peterson & Peterson, 2020). Cluster number was selected using silhouette width from cluster (Maechler et al., 2013); individuals were assigned with k-means (base stats). Ordinations comprised abundance-weighted PCA using FactoMineR (Lê et al., 2008) and RDA using vegan, with the significance of the RDA models assessed using 999 permutations. Correlation matrices and significance tests were computed using *Hmisc*, and the combined correlation–environment visualizations were constructed using *ggcor*. Figures were produced with *ggplot2*, palettes from *RcolorBrewer* (Neuwirth & Neuwirth, 2014), figure assembly and annotation via *ggpubr* (Kassambara, 2020) and *cowplot* (Wilke et al., 2019), with non-overlapping labels via *ggrepel* (Slowikowski et al., 2018). Individual images were placed using *morphr* (https://github.com/jiho/morphr), adapted for the RDA morphoscape. Maps and bathymetry were generated with *rnaturalearth* (Massicotte et al., 2023), *sf* (Pebesma, 2018), *marmap* (Pante & Simon-Bouhet, 2013) and CTD data were read and trimmed using *oce* (Kelley, 2018). All packages were obtained from CRAN unless noted.

## Results

### Hydrography

Hydrographic profiles across the North Pacific transect revealed latitudinal and vertical gradients in environmental conditions across the subarctic, transition, and subtropical zones (Figure 1). Surface temperature increased from the subarctic to the subtropical region, rising from approximately 5 °C in the subarctic, to ∼15 °C in the transition zone, and reaching >25 °C in the subtropics. At depth, subarctic waters remained cold (∼2.4 °C), while the mixed layer depth deepened toward the subtropics. Salinity ranged from ∼25.0 to 35.0 PSU, with relatively fresher surface waters in the subarctic and a gradual increase toward the subtropics; regional differences were strongest in the shallower layers, while deeper layers remained broadly similar across regions. Dissolved oxygen concentrations were highest near the surface (∼250–300 µmol kg⁻¹) and decreased with depth across all regions, forming a pronounced oxygen minimum zone (OMZ) between 400 and 800 m, especially in the subarctic zone. Fluorescence (a proxy for phytoplankton biomass) was concentrated in the upper 100 m and peaked in the transition and subarctic regions compared with the oligotrophic subtropics.

**Figure 1.**
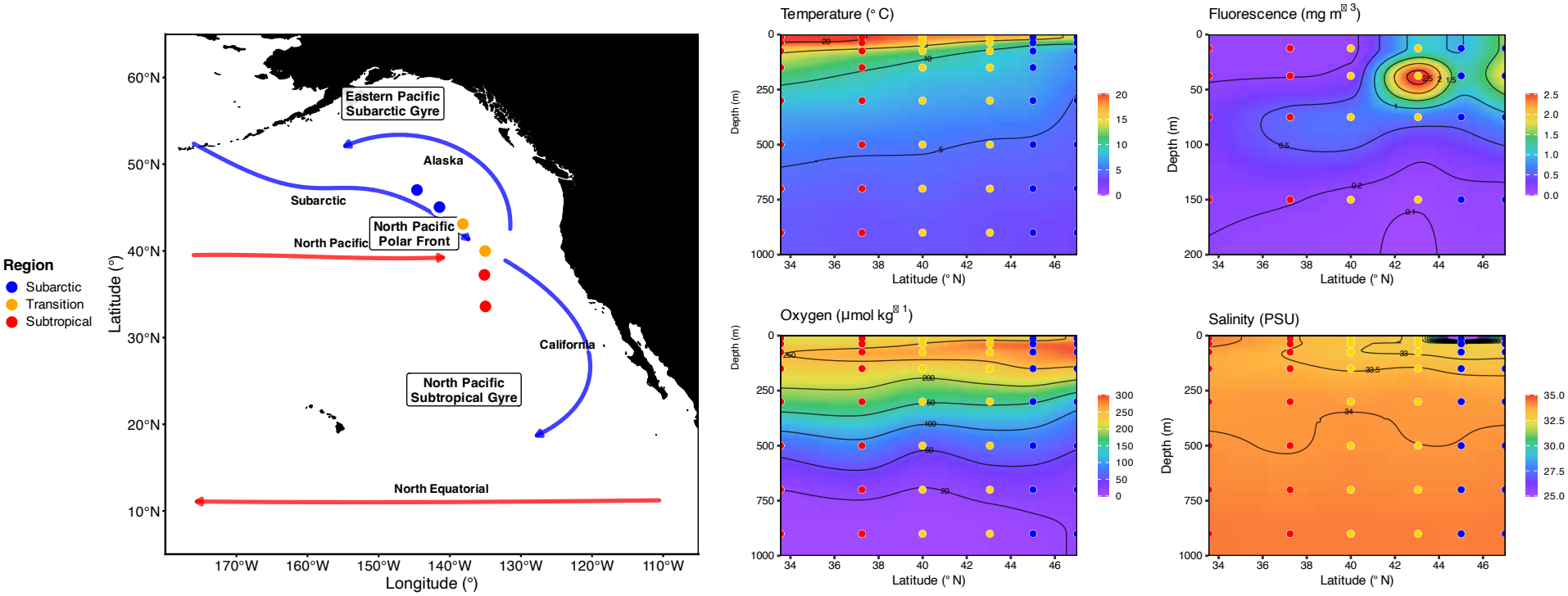
Sampling locations and hydrography of the North Pacific cruise. (A) Map showing the locations of MOCNESS day/night tow pairs. (B–E) Hydrographic profiles derived from CTD casts, illustrating vertical distributions of temperature, oxygen, salinity, and fluorescence across the transect.

### Clustering and Multivariate analysis

Principal component analysis (PCA) of the whole North Pacific community identified four significant axes of variation (Supplementary Figure S1), of which PC1 and PC2 were used to visualize community structure in the trait space (Figure 2). PC1 was primarily defined by size-related variables, while PC2 was dominated by transparency-related variables. Shape-related variables contributed to both axes (Supplementary Figure S2). Overall, regional differences in community structure were reflected mainly by shifts in how broadly individuals occupied this trait space (Figure 2).

**Figure 2.**
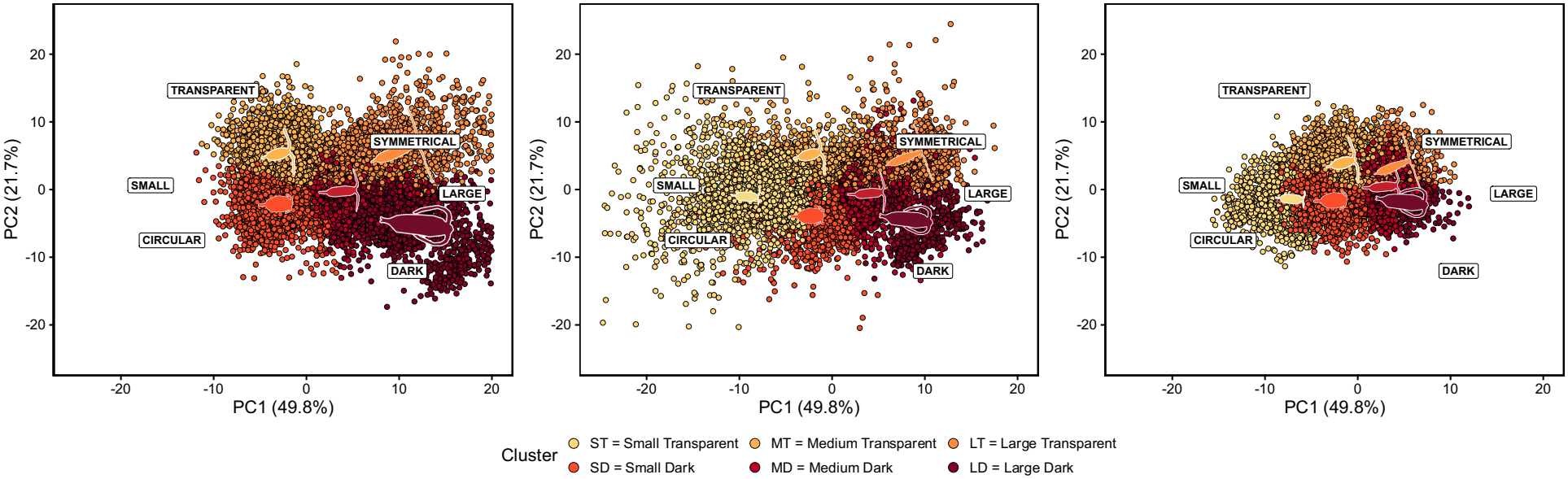
Principal Component Analysis (PCA) of copepod morphological traits across three oceanographic regions: Subarctic (A), Transition (B), and Subtropical (C). Points show individual copepods colored by cluster identity, and cluster centroids are shown as abundance-weighted means within each region using the corresponding copepod illustrations. Large outlined symbols represent abundance-weighted centroids of each morphotype within each region, with symbol shape indicating oceanographic region. Trait labels summarize the morphological characteristics associated with different areas of the ordination. Axis labels indicate the percentage of total variance explained by each component.

Clustering analysis indicated two k-means modal maxima: one at *k* = 2 and another at *k* = 6 (Supplementary Figure S3). Visual inspection of the clusters projected onto the PCA showed that the *k* = 2 clustering pattern was associated with organism size, separating individuals into small and large groups (Supplementary Figure S4). The *k* = 6 solution further subdivided these clusters according to organism transparency, distinguishing between dark and transparent individuals. To then facilitate interpretation of regional patterns in morphospace, the individuals were grouped into the six morphology-based clusters, that represent combinations of body size and transparency: small transparent (ST), small dark (SD), medium transparent (MT), medium dark (MD), large transparent (LT), and large dark (LD).

There was a marked latitudinal shift in morphological structure across regions (Figure 3), with size appearing more variable among regions, whereas transparency remained comparatively conserved (Supplementary Table S3). Across this gradient, the subarctic distribution shifted toward larger-bodied organisms and completely lacked one of the small-sized clusters. The largest and most opaque cluster, LD, reached its maximum abundance in this region, although it also showed the greatest size variability, including a bimodal length distribution. In terms of abundance composition, SD contributed the largest share in the subarctic, followed by MT and LD, whereas LT and MD contributed less; ST was nearly absent (34 of a total of 20267 images), and was excluded from further analyses for this region. The transition zone exhibited the widest dispersion along both PC axes, with clusters spanning a broad area of morphospace. This pattern was especially pronounced among the smaller calanoids, which showed greater spread than in either the subtropical or subarctic regions. The transition zone was strongly dominated by ST, followed by MD and SD, while MT, LD, and LT occurred at similarly lower proportions. In contrast, the subtropical assemblage was the most compact, with individuals concentrated within a narrower region of trait space and displaying the clearest size-structured profile: small clusters dominated, and abundance decreased progressively with increasing size, following the sequence ST, SD, MT, MD, LT, and LD.

**Figure 3.**
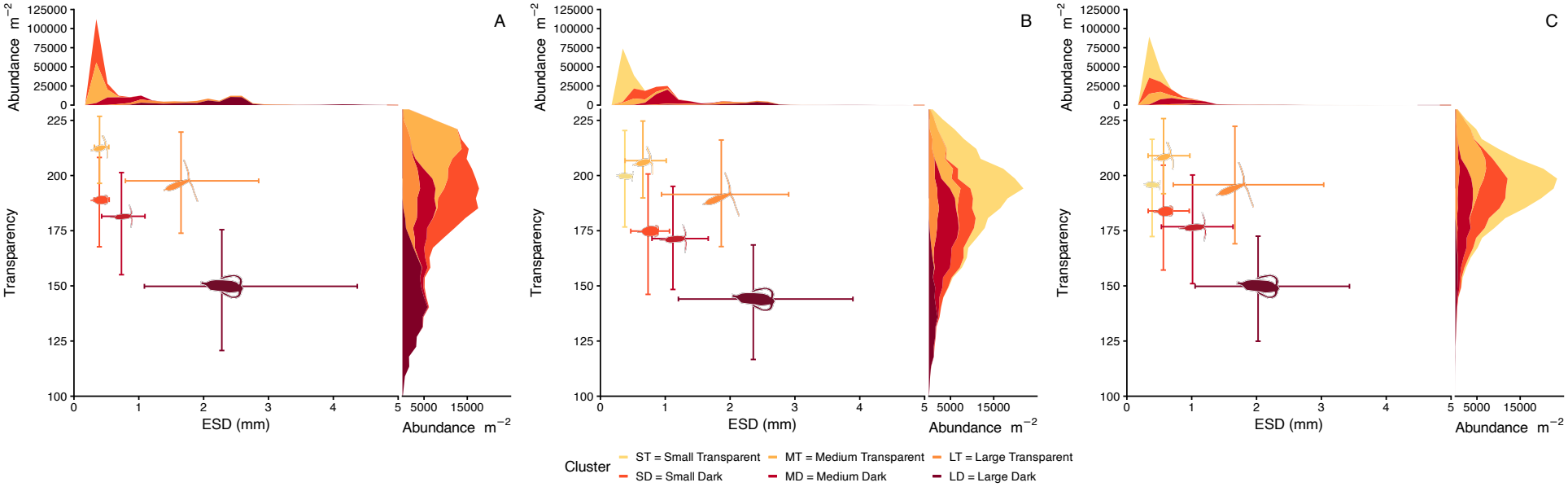
Regional summaries of copepod size and transparency based on cluster structure, shown for the Subarctic (A), Transition (B), and Subtropical (C) regions. In each region, the central panel displays the cluster mean equivalent spherical diameter (ESD, mm) versus mean transparency, with horizontal and vertical bars indicating the 5th–95th percentile ranges of ESD and transparency, respectively; cluster means are marked with the corresponding copepod icons. Marginal panels show abundance-weighted distributions of ESD (top) and transparency (right).

### Vertical Distribution and behavior

A cluster-specific pattern in both migratory behavior and vertical distribution was observed within and across regions (Figure 4). Overall, non-migratory (resident) calanoids dominated in all regions, with the mean proportion of residents (averaged across clusters) highest in the Subarctic (83.3% residents; 16.7% migrators), intermediate in the Subtropical (67.9% residents; 32.1% migrators), and lowest in the Transition (63.7% residents; 36.3% migrators), indicating that migration was most relevant in the Transition zone. Within each region, the proportion of resident calanoids varied markedly among clusters. In the Subarctic, migration was lowest in MT and LD (12.7% and 10.2% migrators, respectively) and higher in SD (24.3%), MD (17.9%), and LT (18.4%). In contrast, the Transition region showed the highest migratory proportions in the smallest clusters, ST and SD (67.1% and 60.4% migrators), followed by intermediate migration in the medium clusters MT and MD (32.7% and 33.7%), and markedly lower migration in the large clusters LT and LD (12.5% and 11.3%). The Subtropical region exhibited a comparatively even distribution of behaviors across clusters (21.8–42.3% migrators), with LD showing the highest migratory proportion (42.3%) and MT the lowest (21.8%). Together, these patterns show that the balance between resident and migratory calanoids is strongly morphology-dependent and shifts regionally, with the environmental conditions of the Transition zone selecting for the greatest relative contribution of migrators.

**Figure 4.**
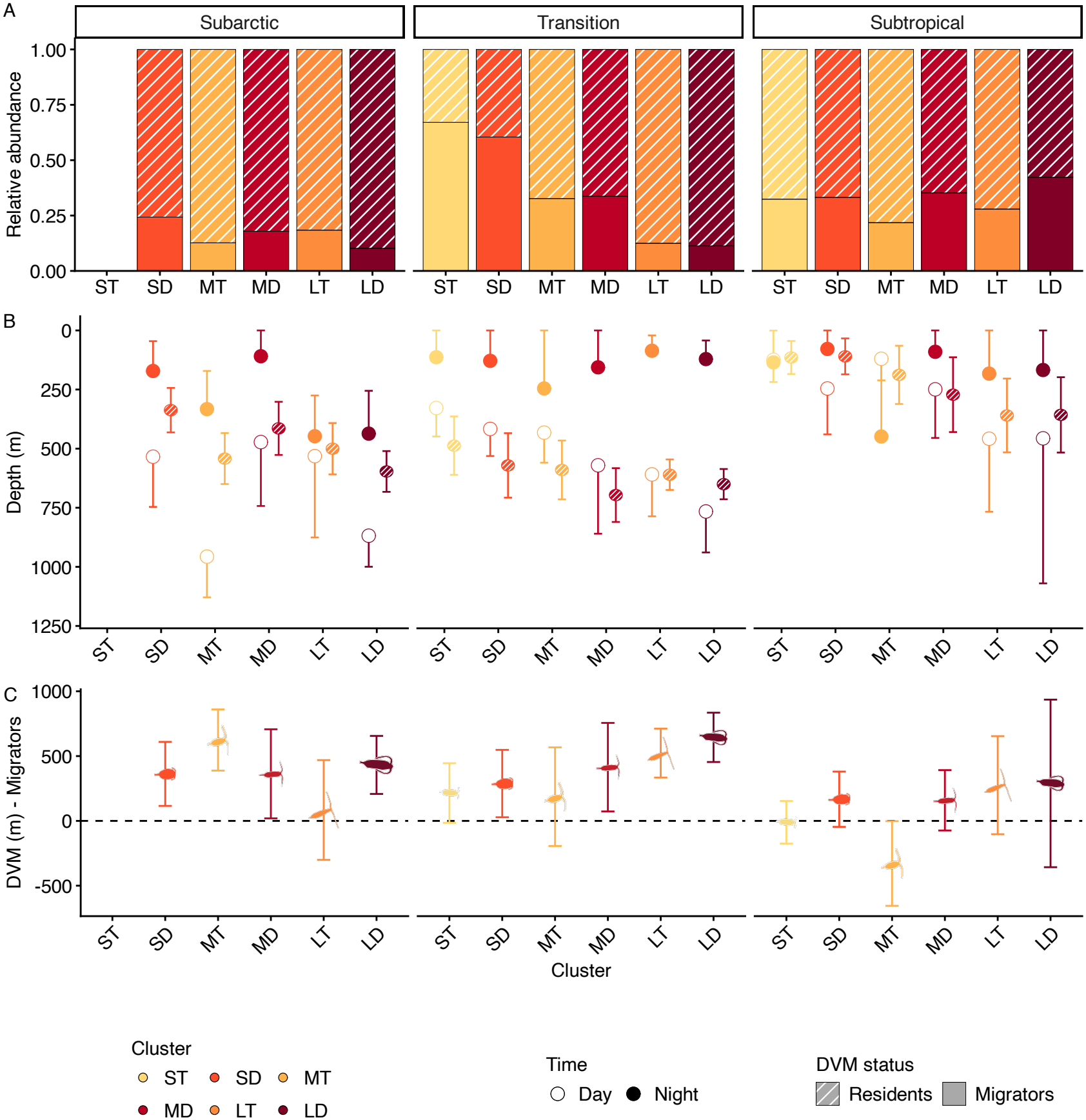
Resident and migratory behaviours across clusters and regions. (A) Stacked bars show the relative abundance of the Resident component (striped) and Migrator component (solid) for each morphological cluster within each region. (B) Weighted mean depth (WMD) is shown for each cluster and region, separated by time of day, with day represented by open circles and night by filled circles for the migratory component; the striped circular marker denotes the resident component’s WMD. Error bars represent approximate 95% confidence intervals around WMD. (C) Migrator diel vertical migration (DVM) amplitude is shown for each cluster and region; error bars represent approximate 95% confidence intervals obtained by propagating the daytime and nighttime WMD standard errors. Morphological clusters are ST, small transparent; SD, small dark; MT, medium transparent; MD, medium dark; LT, large transparent; and LD, large dark. Cluster colours are consistent across panels, and regions are Subarctic, Transition and Subtropical.

Resident (non-migratory) calanoids exhibited a strong morphology-specific vertical structure, such that each morphological cluster occupied a characteristic position in the water column (Figure 4). Across regions, clusters followed a consistent shallow-to-deep pattern, indicating conserved vertical partitioning within the resident community. This structure reflects the two primary morphological traits captured by the clustering: size (S–M–L) and transparency (T vs D). Depth generally increased from small to large clusters, but within the same size class the paired transparency clusters were also generally offset, with darker (D) clusters present at greater depths that their transparent counterparts (T), demonstrating vertical segregation beyond size alone. Although this morphology-based structure was maintained across regions, the resident community shifted in absolute depth, with all clusters occurring shallower in the Subtropical, deeper in the Subarctic, and deepest in the Transition zone. Together, these patterns indicate that resident vertical habitat is structured by the combined morphological traits of each cluster, while regional context modulates the depth at which these cluster-specific distributions are expressed.

For migrators, day–night WMDs revealed stronger regional contrasts. During the day, migrators generally followed the same cluster-related pattern in vertical position observed for resident calanoids, especially within the Transition zone. In the Transition region, daytime migrators displayed a highly structured depth distribution, with WMD increasing linearly across clusters. In the Subarctic and Subtropical, the same general pattern was evident but was less regular, largely due to variations in MT migration, which departed from its expected depth relative to the other clusters. Within-cluster comparisons of resident and migratory vertical distributions further emphasized these regional differences. In the Subarctic and Subtropical, resident WMDs generally fell between the daytime and nighttime positions of migrators. In contrast, in the Transition zone residents were more frequently found at similar depths to, or deeper than, daytime migrators across most clusters; LD was the clearest exception, with residents also occurring shallower than daytime migrators.

Beyond just the depth of occurrence, the amplitude of migration was cluster-specific and varied among regions (Figure 4). Across regions, a general trend emerged in which, within clusters of similar size, the darker (D) counterpart typically exhibited a greater migration amplitude, suggesting that migration behavior is more closely associated with transparency; the main exception was the Subarctic medium group, where MT migrated more than MD. Differences among clusters were also apparent across regions, with ST and MT showing the strongest regional variation in their vertical behavior, considering both daytime depth and migratory extent.

### Morphotype similarity and environmental effects

Redundancy analysis (RDA) conducted separately on daytime observations revealed regional differences in how environmental conditions structured Calanoida morphological variation (Figure 5). All three models were significant but explained a modest proportion of the total morphological variance, with 4.79% explained in the Subarctic, 12.79% in the Transition, and 14.27% in the Subtropical region (R²). Each model contained four constrained axes. In the Subarctic, RDA1–RDA4 accounted for 93.62%, 4.50%, 1.78%, and 0.10% of the constrained variance, respectively. The corresponding values were 97.23%, 2.22%, 0.54%, and 0.01% in the Transition and 80.22%, 18.34%, 0.89%, and 0.55% in the Subtropical region. Thus, RDA1 and RDA2 together represented most of the environmentally constrained morphological variation in all three regions.

**Figure 5.**
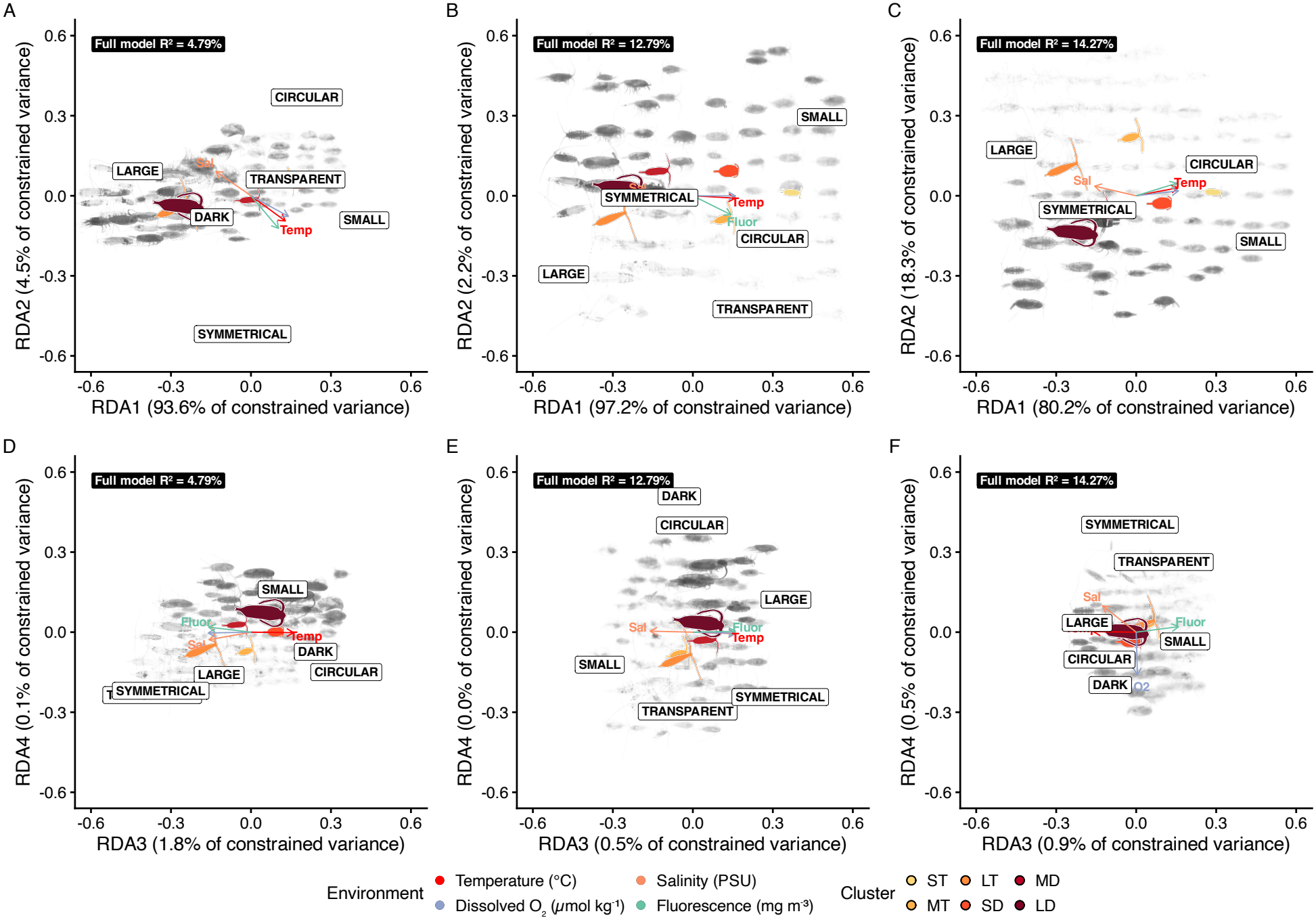
Daytime redundancy analyses showing relationships between calanoid morphological variation and environmental conditions in the Subarctic (A, D), Transition (B, E), and Subtropical (C, F) regions. The upper panels show RDA1 and RDA2, and the lower panels show RDA3 and RDA4. Axis labels indicate the percentage of total constrained variance represented by each axis, while the full-model value indicates the percentage of total morphological variance explained by temperature, salinity, dissolved oxygen, and fluorescence together. Arrows show the direction and strength of each environmental gradient, and colors identify the six morphological clusters. Cluster icons mark abundance-weighted cluster centroids, with icon size scaled to mean equivalent spherical diameter (ESD) per cluster.

Although all four predictors (temperature, salinity, dissolved oxygen, fluorescence) were significant within each region, their unique contributions accounted for only part of the morphological variation explained by each regional model. In the Subarctic, dissolved oxygen uniquely accounted for approximately 59.1% of the adjusted variation explained by the full model, followed by fluorescence at 18.3%, salinity at 2.4%, and temperature at 1.8%. In the Transition region, oxygen had the largest unique contribution at 42.5%, followed by salinity at 8.9%, temperature at 0.9%, and fluorescence at 0.8%. In the Subtropical region, salinity contributed the largest unique fraction at 29.1%, followed by temperature at 9.7%, fluorescence at 7.9%, and oxygen at 5.8%. These findings suggest a latitudinal shift in the dominant drivers of morphological variation. Temperature and salinity gain importance in warmer, oligotrophic waters, while oxygen becomes more important at higher latitudes where oxygen gradients are typically stronger and suboxic layers can be relatively shallower.

The daytime model explained a greater proportion of total morphological variance than the nighttime model, with 8.91% explained during the day compared with 5.61% at night. The full nighttime models, including all four constrained axes, explained 3.71% of the total morphological variance in the Subarctic, 7.56% in the Transition, and 9.54% in the Subtropical region. The combined day–night analysis showed intermediate explanatory power, with the full model explaining 6.48% overall and 3.93%, 7.95%, and 10.41% in the Subarctic, Transition, and Subtropical regions, respectively. Daytime and nighttime RDAs also differed in the relative influence of the environmental predictors (Supplementary Figure S4).

Centroid-based comparisons revealed the extent to which each morphotype was morphologically conserved or shifted across regions (Figure 6). Morphological similarity varied among morphotypes, indicating that some trait combinations were more geographically conserved than others. RDAs performed separately for each cluster within each region further showed that morphology–environment associations varied across regions and morphotypes (Supplementary Table S4). We compared these patterns with changes in daytime depth and migration amplitude to assess where regional behavioral differences coincided with morphological shifts or changes in environmental associations (Figures 4 and 6).

**Figure 6.**
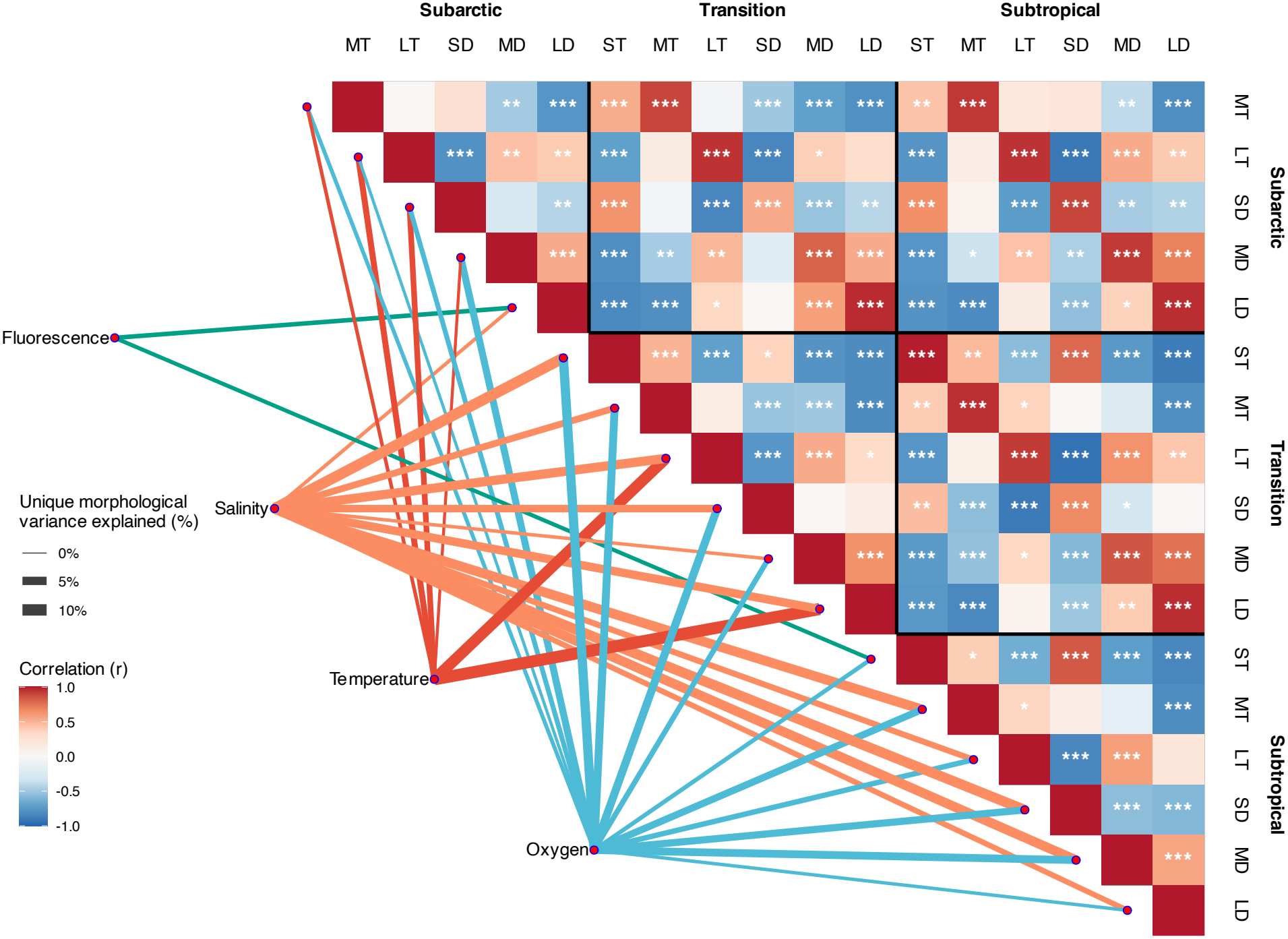
Morphological similarity and environmental associations across clusters and regions. The heatmap shows Pearson correlations among abundance-weighted morphological centroids for each cluster × region, using day and night data. Asterisks indicate significance (*P < 0.05; **P < 0.01; ***P < 0.001). Colored links show environmental associations from daytime RDAs. Link thickness represents each environmental variable’s unique adjusted R², expressed as the percentage of morphological variation explained after accounting for the other three predictors. Up to the two strongest significant positive links are shown per cluster × region (P ≤ 0.05; 999 permutations).

ST and MT showed similar regional patterns in vertical behavior and the strongest behavioral shifts among regions. Both occupied progressively shallower daytime depths and showed lower migration amplitudes toward the Subtropical. These behavioral shifts were accompanied by regional changes in their morphology–environment associations, although the relative importance of the environmental predictors differed between the two morphotypes. In the Subtropical, oxygen and fluorescence made the largest unique contributions for ST, whereas salinity and oxygen made the largest contributions for MT.

SD and MD showed comparatively smaller regional changes in migration amplitude but greater regional differences in morphology. Their daytime vertical positions nevertheless shifted among regions, indicating that changes in morphology and vertical habitat occurred without similarly large changes in migratory extent. Their morphology–environment associations also differed regionally, with oxygen and temperature contributing more strongly in the higher-latitude regions and salinity becoming more important toward the Subtropical.

LT and LD retained highly similar morphology but migrated more in the Transition than in the other regions. Their greater migration coincided with stronger morphology–environment associations in the Transition, where temperature and salinity made the largest unique contributions for both clusters. Elsewhere, temperature led for LT and fluorescence for LD in the Subarctic, while salinity led for both in the Subtropical.

## Discussion

Across the North Pacific, morphotypes showed general patterns of depth partitioning and migration despite regional shifts in community composition. These patterns suggest that morphological trait combinations may reflect different ecological strategies for balancing feeding opportunities, predation risk, and physiological constraints. Regional conditions appeared to influence the depths occupied and distances migrated within each morphotype, potentially changing where particular strategies are advantageous. Residents dominated all regions, highlighting the importance of habitat partitioning alongside diel vertical migration in structuring these communities. The coexistence of resident and migratory strategies, together with differences in vertical position, may therefore shape both trophic interactions within depth layers and the transfer of organic matter between them.

Among the traits used to define the morphotypes, size and transparency were particularly informative for interpreting patterns of vertical habitat use. Larger morphotypes generally occupied deeper water, while darker forms occurred slightly deeper than transparent forms of comparable size, indicating that transparency provided information beyond size alone. Together, these patterns revealed a near-linear relationship between morphotype and daytime depth, suggesting a size- and transparency-related “allometric” component to vertical habitat use. This relationship may be important for trait-based models and estimates of active carbon transport because the depths occupied by migrating zooplankton determine where respiration, excretion, and egestion contribute to carbon transfer below the surface layer (Clements et al., 2025; Maas et al., 2021). Transparency was also associated with DVM amplitude, with darker morphotypes generally migrating farther than their transparent counterparts. Barth et al., 2023 likewise linked DVM patterns to both size and transparency, with darker copepods in their study also often exhibiting stronger migration signals. Hays et al., 1994 found a relationship between pigment concentration and DVM among smaller copepods, but not across all copepod taxa, suggesting that the ecological meaning of transparency may vary with body size. In smaller copepods, transparency may be more closely linked to pigmentation and other surface properties, whereas in larger copepods it may also reflect differences in internal composition, including lipid reserves and locomotory tissues, with potential consequences for swimming, energetics, and escape performance. This broader interpretation is consistent with recent work showing that pigmentation in copepods is multifunctional and may be associated not only with photoprotection, but also with antioxidant capacity, metabolism, growth, reproduction, and body condition (Vilgrain et al., 2023). More detailed work on copepod optical properties, and their direct functional significance is needed to clarify the mechanisms underlying these patterns. Since transparency is influenced by the exoskeleton and surrounding tissues, there may be a tradeoff between an organism’s transparency and its ability to swim long distances during DVM. The stronger muscles required for sustained swimming, along with the thicker body walls needed to anchor them, could impose a physiological constraint on achieving high levels of transparency. In this sense, transparency may function both as a cause and a consequence; it integrates traits that influence vertical migration while also emerging from the physiological and structural demands associated with that migration. Although transparency and diel vertical migration have both been extensively studied in zooplankton, the potential biomechanical and physiological tradeoff linking transparency to migration capacity has received little explicit attention and may also have implications for carbon flux, as more opaque zooplankton communities have been associated with greater carbon export (Perhirin et al., 2024).

Within this transparency-related framework, size nevertheless remained an important determinant of daytime depth, with larger morphotypes generally occurring deeper and smaller morphotypes remaining shallower. This overall size–depth relationship is consistent with earlier studies showing that body size is a major predictor of copepod vertical position, as larger individuals may also have greater locomotory capacity to sustain longer vertical migrations. In Arctic assemblages larger copepods occupy deeper daytime strata, a pattern interpreted as reflecting stronger predation risk together with differences in food distribution (Fortier et al., 2001). Ohman & Romagnan (2016) likewise found a consistent size dependence in both day and night depths across diverse copepod assemblages, although in their study the strongest migration was expressed by intermediate-sized individuals rather than by the largest forms. This difference may reflect our narrower focus on calanoids, our use of morphology-based clusters instead of size alone, and the fact that their study included larger copepods than ours. Body size is closely linked to multiple ecological and physiological processes because it strongly influences the rates at which organisms process and transform energy, thereby shaping the fundamental activities of survival, growth, and reproduction. Over evolutionary time, the interaction between metabolism, body size, and environmental conditions has produced well-known ecogeographic gradients (Chiba et al., 2015; Rombouts et al., 2009). Consistent with these expectations, our results revealed size structuring across regions, with larger organisms dominating in the colder subarctic waters and progressively smaller forms becoming more prevalent toward lower latitudes. This pattern agrees with the broadly documented decline in copepod body size with increasing temperature and with Bergmann-like size trends described in marine copepods (Campbell et al., 2021). The latitudinal shift was especially evident in the larger clusters, which were also the easiest to associate with broad taxonomic groups. In particular, these clusters appeared to include images consistent with *Neocalanus*, which were most strongly represented in the subarctic region, less frequent in the transition zone, and nearly absent in the subtropical region (Kobari & Ikeda, 2001). This pattern matches the well-established biogeography of *Neocalanus* spp., which are characteristic large grazing calanoids of the subarctic North Pacific and are closely associated with cold, productive waters and strongly seasonal life histories (Chiba et al., 2012; Miller et al., 1984).

Regional differences in the proportion of resident and migratory calanoids likely reflect a context-dependent balance between the benefits and costs of diel vertical migration. The main advantage of DVM is generally interpreted as predator avoidance, because ascent into food-rich surface waters at night and descent during the day reduces exposure to visually hunting predators, while still allowing access to near-surface production. The costs arise from the energetic expense of migration and from repeatedly crossing gradients in temperature, oxygen, and food availability (Bandara et al., 2021; Hays, 2003). In our study, migrators were proportionally most common in the Transition zone, which represented a more intermediate hydrographic setting where the vertical environmental profile may have imposed lower costs of daily movement than in the Subarctic or Subtropical regions. In addition, the Transition zone showed the highest chlorophyll *a* value, potentially increasing the reward of nocturnal ascent by enhancing feeding opportunities near the surface, emphasizing that it is the cost benefit analysis of grazing opportunities versus predation risk that favors success of migratory organisms. An important observation, however, was that our assemblage was dominated by residents in all regions. Although this may appear inconsistent with the prominence of DVM in the literature, it is consistent with global datasets, and agrees with evidence that migration is often partial rather than universal, with resident and migratory strategies coexisting within the same population or community (Hays et al., 2001). These observations suggest that the regional balance between resident and migratory calanoids in our dataset most likely reflects spatial variation in the trade-off between predator avoidance, feeding opportunity, and the physiological costs of vertical movement, and suggests that more analysis of the biogeochemical roles and specific traits of non-migratory species is warranted.

Vertical habitat use differed among clusters and regions, but the observed patterns suggest that morphotypes responded to regional conditions through different combinations of morphological and behavioral variation rather than through fixed depth preferences alone. These contrasting responses indicate that regional environmental differences do not necessarily produce the same morphological and behavioral changes across morphotypes. The parallel responses of ST and MT were particularly notable because both transparent morphotypes showed strong regional changes in vertical behavior across body sizes. Both shifted toward shallower daytime habitats and reduced migration toward the Subtropical. Their reduced migration could reflect a lower benefit of deep daytime refuge or daily vertical movement under subtropical conditions. Transparency may reduce visual detectability and therefore the need for deep daytime refuge, potentially allowing these morphotypes to remain closer to the surface when local conditions are favorable. In contrast, SD and MD showed some of the greatest regional morphological differences, while their migration amplitudes remained comparatively similar among regions. Their darker appearance may also be associated with ecological factors not directly represented by the measured hydrographic variables. Light availability and predation pressure, for example, could influence the costs and benefits of occupying particular depths and contribute to behavioral differences across regions. Their morphological variation raises the possibility that morphology responds to regional conditions while their overall migratory strategy remains relatively consistent. Although our data do not allow direct inference about evolutionary mechanisms, previous work in copepods shows that environmental gradients can modify trait expression through phenotypic plasticity, and such responses across latitudinal hydrographic regimes could potentially contribute to longer-term adaptive divergence (Aguilera & Bednaršek, 2022). LT and LD showed yet another pattern, with regional differences expressed more strongly in migration than in morphology. Both large morphotypes migrated farther in the Transition region, suggesting that environmental or ecological conditions there increased the relative benefit of vertical movement without substantial changes in their overall morphological strategy. Regional environmental differences could also contribute to changes in their vertical habitat, as these gradients can influence metabolic demand and physiological constraints (Cass & Daly, 2014; Roman et al., 2019). Their ability to occupy deeper daytime habitats may provide access to suitable refuges across regions, while the extent of nighttime ascent may respond more strongly to regional differences in surface conditions or feeding opportunities. Smaller regional differences in mesopelagic than epipelagic conditions could also contribute to the relative stability of their daytime habitat across regions (Matthews & Blanco-Bercial, 2023). Under this view, water-column partitioning may reflect trade-offs between seeking suitable environmental conditions through behavioral adjustment and responding to different conditions through morphological changes that support different behavioral strategies. This regional differentiation is broadly consistent with trait-based studies showing that environmental constraints are an important force structuring copepod functional composition across the North Pacific (Tang et al., 2022).

Although migratory behavior differed among morphotypes, vertical distribution itself appeared to be more strongly constrained by geographic region, with deeper vertical positioning more pronounced at higher latitudes across all morphological clusters. This suggests that vertical position was shaped primarily by regional environmental forcing rather than by morphological cluster identity alone. This pattern is notable because it runs counter to the simple expectation derived from basin scale optical gradients in the North Pacific, where the subtropical gyre is generally characterized by lower surface chlorophyll and lower optical attenuation than the subarctic gyre, implying clearer waters in the subtropics and, under a purely light driven expectation, potentially deeper daytime refuge there. However, because the same latitudinal shift in refuge depth was expressed across all clusters in our study, optical attenuation alone appears insufficient to explain the observed pattern. Instead, our results suggest that oxygen and productivity together played a stronger role in structuring vertical habitat use, particularly in the higher-latitude regions. Dissolved oxygen emerged as the strongest independent predictor of constrained morphological variation in the Subarctic and Transition regions, indicating that oxygen gradients were closely associated with how trait composition was structured across the water column. Rather than simply reflecting oxygen limitation and habitat compression, this pattern may point to an ontogenetic signal, in which certain morphotypes or developmental stages are actively seeking low-oxygen layers. In this sense, low oxygen may not only function as a physiological constraint, but also as part of a selective habitat refuge that reduces predation risk or mediates stage-specific ecological trade-offs, consistent with the idea that copepod vertical distributions can track oxygen availability in a non-random and ecologically meaningful way (Maas et al., 2014; Wishner et al., 2020). This interpretation also helps connect the oxygen signal with the stronger influence of fluorescence in these same regions. If higher productivity in the subarctic and transition regions supports stronger predator–prey interactions, then the use of low-oxygen layers as refuge may become more advantageous, helping explain why deeper vertical positioning is more pronounced at higher latitudes.

While weighted mean depth is a useful summary of vertical position and migration amplitude (Ohman & Romagnan, 2016), it condenses a full profile into a single value and can miss thin layers or bimodal distributions. The same depth intervals were applied in all regions, even though the depth and sharpness of the thermocline, chlorophyll maximum, and oxycline differ from the Subarctic to the Subtropics. Thin layers of copepods tied to these features may therefore have been captured in some regions but smoothed out in others, which tends to blur regional contrasts (Benoit-Bird et al., 2009). Net sampling adds further biases that point in the same direction. Because zooplankton are patchily distributed, any set of tows captures only part of the underlying variability. Net avoidance can be stronger during the day and for larger individuals, potentially leading to undersampling of large copepods, while the mesh size may also underrepresent the smallest fraction of the copepod community, including early developmental stages, although the net size used (150 µm) is smaller than the common 200 µm used for most zooplankton sampling effort. Thus, the sampled community may not fully represent either extreme of the copepod size spectrum. Sampling also stopped at approximately 1000 m, so deep-living copepods that may contribute to shallower layers were not captured. The most difficult confound to separate from this latitudinal signal is the seasonal aspect. Sampling covered a single time of year, and in the Subarctic the annual descent of large calanoids such as *Neocalanus* spp. into diapause means that some of the apparent deepening at high latitudes may reflect life-history rather than active diel behavior. The focus on day–night contrasts partially buffer this source of uncertainty, because diapausing individuals should remain at depth regardless of time of day, but the seasonal and latitudinal signals cannot be fully disentangled from a single sampling period. Despite these limitations there were clear patterns of migration behavior among morphological clusters that were then modulated by region.

Overall, these patterns suggest that vertical habitat use is best understood not as the response to a single driver, but as the outcome of interacting environmental gradients and ecological trade-offs. Large image-based datasets, using either net samples or in-situ instrumentation, will help to delineate the drivers and tipping points that shape the complex interplay between interspecies interactions and environmental pressures underlying the realized niche. These findings suggest the promise of an emergent eco-evolutionary understanding of the various morphological and behavioral solutions to pelagic life. They provide a very different framework for measuring zooplankton contributions to marine ecosystems, compared to the historical duality of species specific or total biomass descriptions, and are poised to change how we model and interpret the distribution and functional role of the zooplankton in both the present and future ocean.

## Acknowledgments

This research was supported by the National Science Foundation under grants OCE-1948162 and OCE-1041068, the Advanced Research Projects Agency-Energy (ARPA-E) grant award DE-AR0001834, and the French Agence Nationale de la Recherche (ANR) under grant ANR-22-CE02-0023-01 (project TRAITZOO) and of the Institut Universitaire de France (ZOOTRAIT project). As a public servant, SDA wishes to thank public taxpayers who fund her salary. We thank the captain and crew of the R/V New Horizon and the science party of cruise NH1208 conducted as part of the OAPS project. ZooSCAN image processing was carried out by Hannah Gossner. The authors would like to thank all the participants to the ANR TRAITZOO project for their fruitful discussions during the project annual meetings. During manuscript preparation, we used ChatGPT (OpenAI) to correct grammatical errors and improve the clarity of text written by the authors.

## Author Contribution Statement

RBRP: data curation, formal analysis, investigation, methodology, visualization, writing (original draft). AEM: conceptualization, funding acquisition, methodology, resources, project administration, writing (review and editing). SDA: methodology, writing (review and editing). LBB: conceptualization, funding acquisition, methodology, supervision, resources, project administration, writing (review and editing). Rocio B. Rodriguez-Perez and Leocadio Blanco-Bercial are accountable for the integrity of the data, analysis, and presentation of the findings as a whole.

## Data Availability Statement

Cruise metadata and logs are available through the BCO-DMO OAPS project at https://www.bco-dmo.org/project/2154. All analysis scripts are available on GitHub at https://github.com/rocioblrodriguez/R_Scripts.

