## Supplementary Information for "Linking Morphology and Environment in Calanoid Copepods across the Northeast Pacific"

**Supplementary Table S1.** ZooSCAN imaging settings for zooplankton samples collected in the North Pacific. Samples are identified by cruise, station, and MOCNESS net. Image resolution (dpi) and corresponding pixel size (mm) are reported for each sample.

| Cruise | Station | Moc | Image Resolution | Pixel Size |
| --- | --- | --- | --- | --- |
| nh1208 | 15 | m11 | 2400 | 0.0106 |
| nh1208 | 15 | m12 | 2400 | 0.0106 |
| nh1208 | 21 | m15 | 2400 | 0.0106 |
| nh1208 | 21 | m16 | 2400 | 0.0106 |
| nh1208 | 27 | m19 | 2400 | 0.0106 |
| nh1208 | 27 | m20 | 2400 | 0.0106 |
| nh1208 | 7 | m7 | 4800 | 0.0053 |
| nh1208 | 7 | m7 | 4800 | 0.0053 |
| nh1208 | 7 | m8 | 4800 | 0.0053 |
| nh1208 | 11 | m10 | 4800 | 0.0053 |
| nh1208 | 11 | m9 | 4800 | 0.0053 |
| nh1208 | 21 | m15 | 4800 | 0.0053 |
| nh1208 | 34 | m25 | 4800 | 0.0053 |
| nh1208 | 34 | m26 | 4800 | 0.0053 |

**Supplementary Table S2.** Classification of ZooScan-derived 43 morphological variables into four functional categories used in this study: transparency, size, shape, and complexity.

| Group | Variable | Description |
|---|---|---|
| Transparency | object_mean | Average grey value within the object |
| Transparency | object_stddev | Standard deviation of the grey value used to generate the mean grey value |
| Transparency | object_mode | Modal grey value within the object |
| Transparency | object_min | Minimum grey value within the object (0=black) |
| Transparency | object_max | Maximum grey value within the object (255=white) |
| Transparency | object_intden | Integrated density. The sum of the grey values of the pixels in the object (i.e. = Area*Mean). |
| Transparency | object_median | Median grey value within the object |
| Transparency | object_skew | Skewness (third order moment about the mean) of the histogram of the grey level values |
| Transparency | object_kurt | Kurtosis (fourth order moment about the mean) of the histogram of grey level values |
| Transparency | object_cv | Coefficient of variation of grey values. 100*(stddev/mean) |
| Transparency | object_sr | Index of variation of grey values. 100*(stddev/max-min)) |
| Transparency | object_histcum1 | Grey level at 25% of the normalized cumulative histogram of grey levels |
| Transparency | object_histcum2 | Grey level at 50% of the normalized cumulative histogram of grey levels |
| Transparency | object_histcum3 | Grey level at 75% of the normalized cumulative histogram of grey levels |
| Transparency | object_nb1 | Number of remaining objects in the image after thresholding on level Histcum 1 |
| Transparency | object_meanpos | Relative position of the mean grey. (Mean grey- Max grey)/(Mean grey-Min grey) |
| Transparency | object_nb2 | Number of remaining objects in the image after thresholding on level Histcum 2 |
| Size | object_area | Surface area of the object |
| Size | object_major | Primary axis of the best fitting ellipse for the object |
| Size | object_minor | Secondary axis of the best fitting ellipse for the object |
| Size | object_feret | Maximum ferret diameter, i.e. the longest distance between any two points along the object boundary |
| Size | object_area_exc | Surface area of the object excluding holes (=Area*(1-(%area/100)) |
| Size | object_skelarea | Surface area of skeleton in pixels. In a binary image, the skeleton is obtained by repeatedly removing pixels from the edges of objects until they are reduced to the width of a single pixel. (Berube and Jebrak, 1999) |
| Size | object_convarea | The area of the smallest polygon within which all points of the object fit |
| Size | object_esd | Equivalent spherical diameter. Sqrt(area/π) |
| Shape | object_perim | Length of the outside boundary (perimeter) of the object |
| Shape | object_circ. | Circularity. (4*π*Area)/Perim^2. A value of 1 indicates a perfect circle, a value approaching 0 indicates an increasingly elongated polygon. |
| Shape | object_fractal | Fractal dimension of the object boundary (Berube and Jebrak, 1999) |
| Shape | object_symetrieh | Bilateral horizonal symmetry index (Romagnan et al 2016) |
| Shape | object_symetriev | Bilateral vertical symmetry index (Romagnan et al 2016) |
| Shape | object_symetriehc | Symmetry of the object in relation to the horizontal axis after thresholding the grey level at Histcum 1 value |
| Shape | object_symetrievc | Symmetry of the object in relation to the vertical axis after thresholding at grey level Histcum 1 value |
| Shape | object_convperim | The perimeter of the smallest polygon within which all points of the object fit |
| Shape | object_thickr | Thickness ratio; relationship between the maximum thickness of an object and the average thickness of the object excluding the maximum. |
| Shape | object_elongation | Elongation index. Major axis/minor axis |
| Shape | object_circex | Circularity of the object excluding white pixels. (4*π*area_exc)/perimeter^2 |
| Shape | object_cdexc | Distance between the mass and the grey-level object’s centroids. (centroid^2)/area_exc |
| Complexity | object_slope | Slope of the grey level normalized cumulative histogram |
| Complexity | object_fractal | Fractal dimension of the object boundary (Berube and Jebrak, 1999) |
| Complexity | object_fcons | Measure of contrast based on the texture feature descriptor (Amadasun and King, 1989) |
| Complexity | object_perimareaexc | Index of relative complexity of the perimeter. perimeter/area_exc |
| Complexity | object_feretareaexc | Alternate elongation index. feret/area_exc |
| Complexity | object_perimferet | Index of relative complexity of the perimeter. perim/feret |
| Complexity | object_perimmajor | Alternate index of relative complexity of the perimeter. perim/major |

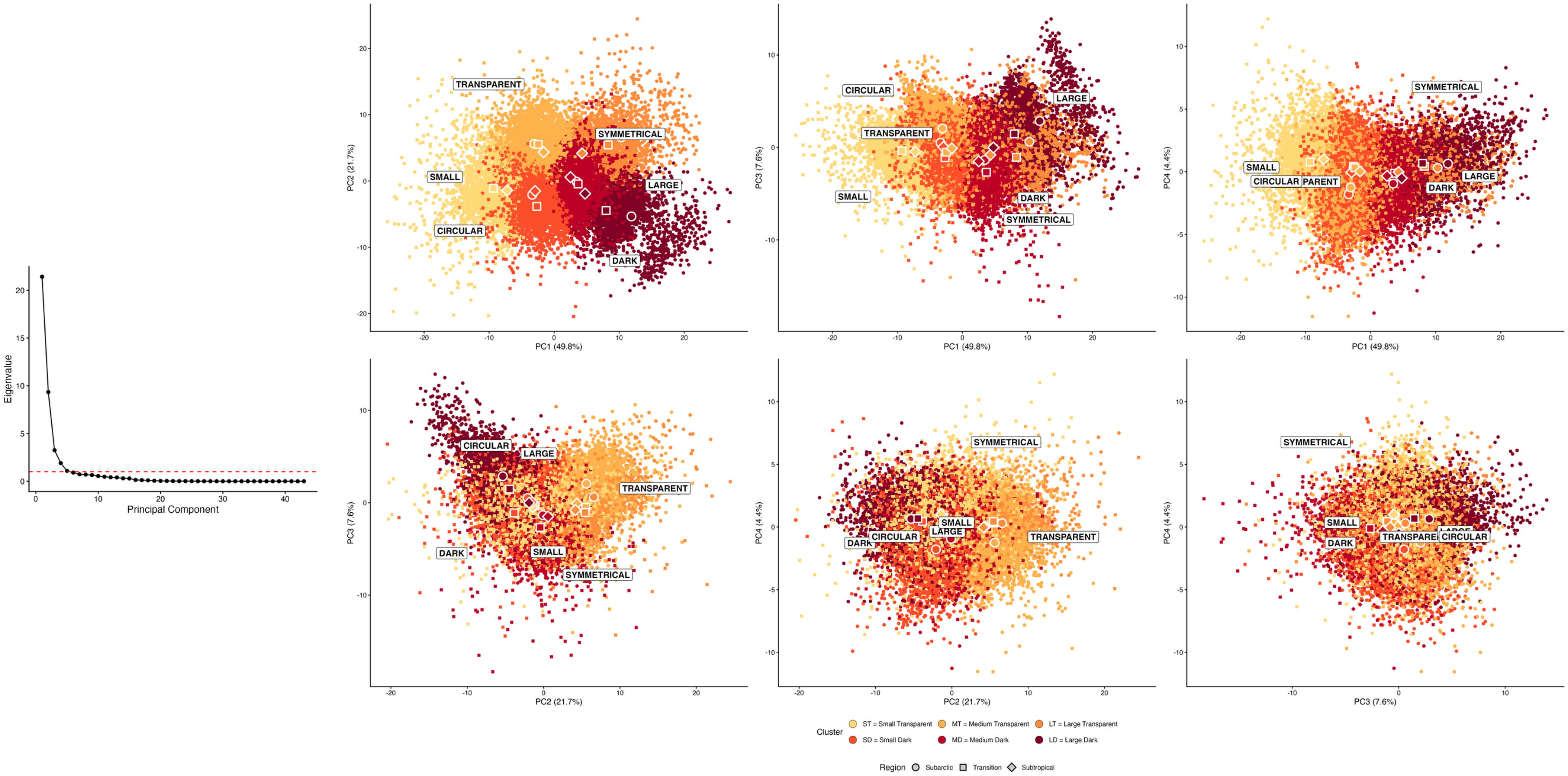


**Supplementary Figure S1.** Abundance-weighted principal component analysis (PCA) of calanoid copepod morphological traits. The scree plot (left) shows eigenvalues for each principal component, with the red dashed line indicating the Kaiser threshold (eigenvalue = 1). The six ordination plots (right) show all combinations of PC1-PC4. Colors distinguish the six morphotypes: small transparent (ST), small dark (SD), medium transparent (MT), medium dark (MD), large transparent (LT), and large dark (LD). Large outlined symbols represent abundance-weighted centroids of each morphotype within each region, with symbol shape indicating oceanographic region. Trait labels summarize the morphological characteristics associated with different areas of the ordination. Axis labels indicate the percentage of total variance explained by each component.

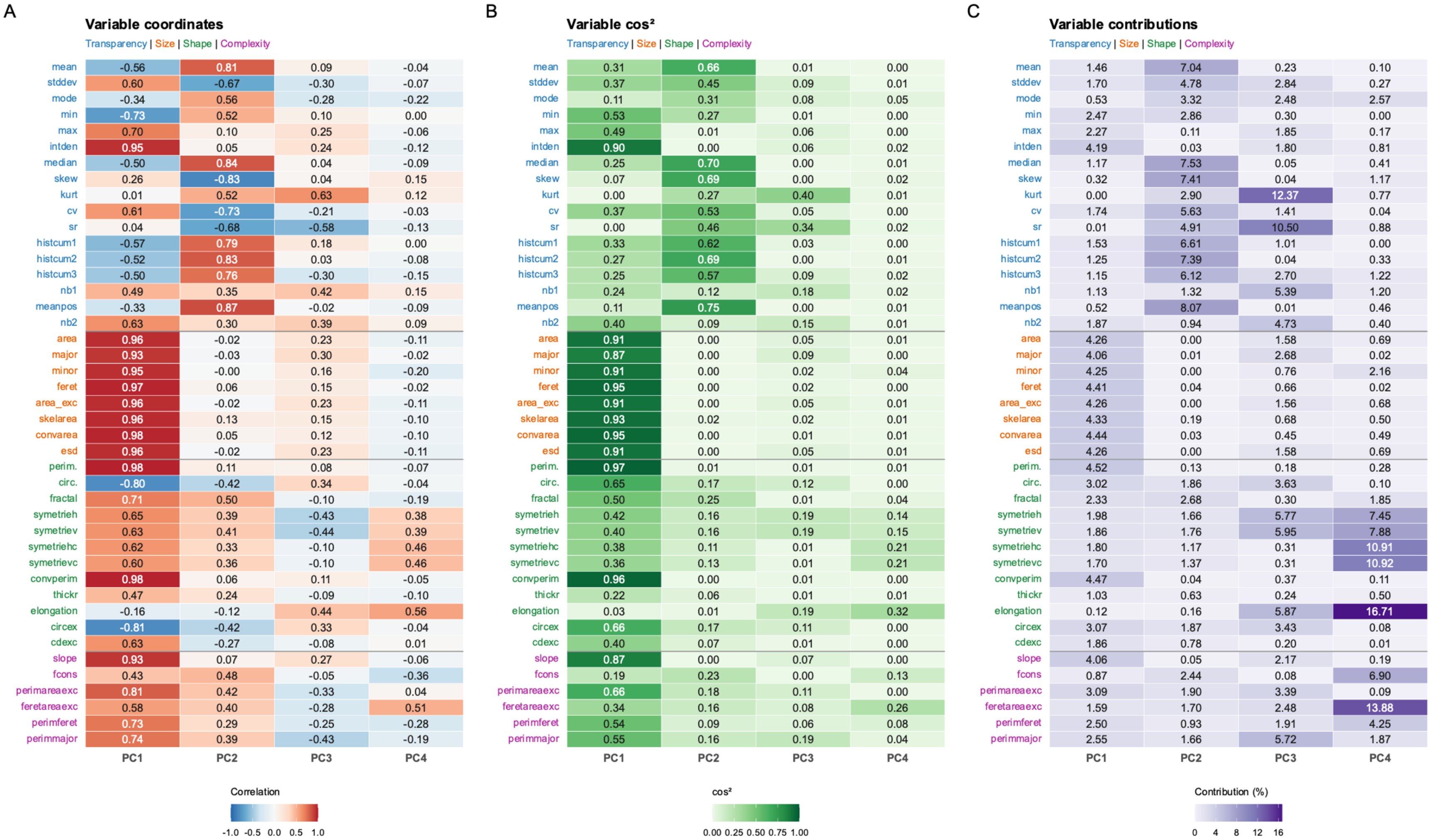

A

**Variable coordinates**

Transparency | Size | Shape | Complexity

| | PC1 | PC2 | PC3 | PC4 |
|---|---|---|---|---|
| mean | -0.56 | 0.81 | 0.09 | -0.04 |
| stddev | 0.60 | -0.67 | -0.30 | -0.07 |
| mode | -0.34 | 0.56 | -0.28 | -0.22 |
| min | -0.73 | 0.52 | 0.10 | 0.00 |
| max | 0.70 | 0.10 | 0.25 | -0.06 |
| intden | 0.95 | 0.05 | 0.24 | -0.12 |
| median | -0.50 | 0.84 | 0.04 | -0.09 |
| skew | 0.26 | -0.83 | 0.04 | 0.15 |
| kurt | 0.01 | 0.52 | 0.63 | 0.12 |
| cv | 0.61 | -0.73 | -0.21 | -0.03 |
| sr | 0.04 | -0.68 | -0.58 | -0.13 |
| histcum1 | -0.57 | 0.79 | 0.18 | 0.00 |
| histcum2 | -0.52 | 0.83 | 0.03 | -0.08 |
| histcum3 | -0.50 | 0.76 | -0.30 | -0.15 |
| nb1 | 0.49 | 0.35 | 0.42 | 0.15 |
| meanpos | -0.33 | 0.87 | -0.02 | -0.09 |
| nb2 | 0.63 | 0.30 | 0.39 | 0.09 |
| area | 0.96 | -0.02 | 0.23 | -0.11 |
| major | 0.93 | -0.03 | 0.30 | -0.02 |
| minor | 0.95 | -0.00 | 0.16 | -0.20 |
| feret | 0.97 | 0.06 | 0.15 | -0.02 |
| area_exc | 0.96 | -0.02 | 0.23 | -0.11 |
| skelarea | 0.96 | 0.13 | 0.15 | -0.10 |
| convarea | 0.98 | 0.05 | 0.12 | -0.10 |
| esd | 0.96 | -0.02 | 0.23 | -0.11 |
| perim. | 0.98 | 0.11 | 0.08 | -0.07 |
| circ. | -0.80 | -0.42 | 0.34 | -0.04 |
| fractal | 0.71 | 0.50 | -0.10 | -0.19 |
| symetrieh | 0.65 | 0.39 | -0.43 | 0.38 |
| symetriev | 0.63 | 0.41 | -0.44 | 0.39 |
| symetriehc | 0.62 | 0.33 | -0.10 | 0.46 |
| symetrievc | 0.60 | 0.36 | -0.10 | 0.46 |
| convperim | 0.98 | 0.06 | 0.11 | -0.05 |
| thickr | 0.47 | 0.24 | -0.09 | -0.10 |
| elongation | -0.16 | -0.12 | 0.44 | 0.56 |
| circex | -0.81 | -0.42 | 0.33 | -0.04 |
| cdexc | 0.63 | -0.27 | -0.08 | 0.01 |
| slope | 0.93 | 0.07 | 0.27 | -0.06 |
| fcons | 0.43 | 0.48 | -0.05 | -0.36 |
| perimareaexc | 0.81 | 0.42 | -0.33 | 0.04 |
| feretareaexc | 0.58 | 0.40 | -0.28 | 0.51 |
| perimferet | 0.73 | 0.29 | -0.25 | -0.28 |
| perimmajor | 0.74 | 0.39 | -0.43 | -0.19 |



B

**Variable $cos^2$**

Transparency | Size | Shape | Complexity

| | PC1 | PC2 | PC3 | PC4 |
|---|---|---|---|---|
| mean | 0.31 | 0.66 | 0.01 | 0.00 |
| stddev | 0.37 | 0.45 | 0.09 | 0.01 |
| mode | 0.11 | 0.31 | 0.08 | 0.05 |
| min | 0.53 | 0.27 | 0.01 | 0.00 |
| max | 0.49 | 0.01 | 0.06 | 0.00 |
| intden | 0.90 | 0.00 | 0.06 | 0.02 |
| median | 0.25 | 0.70 | 0.00 | 0.01 |
| skew | 0.07 | 0.69 | 0.00 | 0.02 |
| kurt | 0.00 | 0.27 | 0.40 | 0.01 |
| cv | 0.37 | 0.53 | 0.05 | 0.00 |
| sr | 0.00 | 0.46 | 0.34 | 0.02 |
| histcum1 | 0.33 | 0.62 | 0.03 | 0.00 |
| histcum2 | 0.27 | 0.69 | 0.00 | 0.01 |
| histcum3 | 0.25 | 0.57 | 0.09 | 0.02 |
| nb1 | 0.24 | 0.12 | 0.18 | 0.02 |
| meanpos | 0.11 | 0.75 | 0.00 | 0.01 |
| nb2 | 0.40 | 0.09 | 0.15 | 0.01 |
| area | 0.91 | 0.00 | 0.05 | 0.01 |
| major | 0.87 | 0.00 | 0.09 | 0.00 |
| minor | 0.91 | 0.00 | 0.02 | 0.04 |
| feret | 0.95 | 0.00 | 0.02 | 0.00 |
| area_exc | 0.91 | 0.00 | 0.05 | 0.01 |
| skelarea | 0.93 | 0.02 | 0.02 | 0.01 |
| convarea | 0.95 | 0.00 | 0.01 | 0.01 |
| esd | 0.91 | 0.00 | 0.05 | 0.01 |
| perim. | 0.97 | 0.01 | 0.01 | 0.01 |
| circ. | 0.65 | 0.17 | 0.12 | 0.00 |
| fractal | 0.50 | 0.25 | 0.01 | 0.04 |
| symetrieh | 0.42 | 0.16 | 0.19 | 0.14 |
| symetriev | 0.40 | 0.16 | 0.19 | 0.15 |
| symetriehc | 0.38 | 0.11 | 0.01 | 0.21 |
| symetrievc | 0.36 | 0.13 | 0.01 | 0.21 |
| convperim | 0.96 | 0.00 | 0.01 | 0.00 |
| thickr | 0.22 | 0.06 | 0.01 | 0.01 |
| elongation | 0.03 | 0.01 | 0.19 | 0.32 |
| circex | 0.66 | 0.17 | 0.11 | 0.00 |
| cdexc | 0.40 | 0.07 | 0.01 | 0.00 |
| slope | 0.87 | 0.00 | 0.07 | 0.00 |
| fcons | 0.19 | 0.23 | 0.00 | 0.13 |
| perimareaexc | 0.66 | 0.18 | 0.11 | 0.00 |
| feretareaexc | 0.34 | 0.16 | 0.08 | 0.26 |
| perimferet | 0.54 | 0.09 | 0.06 | 0.08 |
| perimmajor | 0.55 | 0.16 | 0.19 | 0.04 |



C

**Variable contributions**

Transparency | Size | Shape | Complexity

| | PC1 | PC2 | PC3 | PC4 |
|---|---|---|---|---|
| mean | 1.46 | 7.04 | 0.23 | 0.10 |
| stddev | 1.70 | 4.78 | 2.84 | 0.27 |
| mode | 0.53 | 3.32 | 2.48 | 2.57 |
| min | 2.47 | 2.86 | 0.30 | 0.00 |
| max | 2.27 | 0.11 | 1.85 | 0.17 |
| intden | 4.19 | 0.03 | 1.80 | 0.81 |
| median | 1.17 | 7.53 | 0.05 | 0.41 |
| skew | 0.32 | 7.41 | 0.04 | 1.17 |
| kurt | 0.00 | 2.90 | 12.37 | 0.77 |
| cv | 1.74 | 5.63 | 1.41 | 0.04 |
| sr | 0.01 | 4.91 | 10.50 | 0.88 |
| histcum1 | 1.53 | 6.61 | 1.01 | 0.00 |
| histcum2 | 1.25 | 7.39 | 0.04 | 0.33 |
| histcum3 | 1.15 | 6.12 | 2.70 | 1.22 |
| nb1 | 1.13 | 1.32 | 5.39 | 1.20 |
| meanpos | 0.52 | 8.07 | 0.01 | 0.46 |
| nb2 | 1.87 | 0.94 | 4.73 | 0.40 |
| area | 4.26 | 0.00 | 1.58 | 0.69 |
| major | 4.06 | 0.01 | 2.68 | 0.02 |
| minor | 4.25 | 0.00 | 0.76 | 2.16 |
| feret | 4.41 | 0.04 | 0.66 | 0.02 |
| area_exc | 4.26 | 0.00 | 1.56 | 0.68 |
| skelarea | 4.33 | 0.19 | 0.68 | 0.50 |
| convarea | 4.44 | 0.03 | 0.45 | 0.49 |
| esd | 4.26 | 0.00 | 1.58 | 0.69 |
| perim. | 4.52 | 0.13 | 0.18 | 0.28 |
| circ. | 3.02 | 1.86 | 3.63 | 0.10 |
| fractal | 2.33 | 2.68 | 0.30 | 1.85 |
| symetrieh | 1.98 | 1.66 | 5.77 | 7.45 |
| symetriev | 1.86 | 1.76 | 5.95 | 7.88 |
| symetriehc | 1.80 | 1.17 | 0.31 | 10.91 |
| symetrievc | 1.70 | 1.37 | 0.31 | 10.92 |
| convperim | 4.47 | 0.04 | 0.37 | 0.11 |
| thickr | 1.03 | 0.63 | 0.24 | 0.50 |
| elongation | 0.12 | 0.16 | 5.87 | 16.71 |
| circex | 3.07 | 1.87 | 3.43 | 0.08 |
| cdexc | 1.86 | 0.78 | 0.20 | 0.01 |
| slope | 4.06 | 0.05 | 2.17 | 0.19 |
| fcons | 0.87 | 2.44 | 0.08 | 6.90 |
| perimareaexc | 3.09 | 1.90 | 3.39 | 0.09 |
| feretareaexc | 1.59 | 1.70 | 2.48 | 13.88 |
| perimferet | 2.50 | 0.93 | 1.91 | 4.25 |
| perimmajor | 2.55 | 1.66 | 5.72 | 1.87 |



**Supplementary Figure S2.** Morphological-variable interpretation metrics for the abundance-weighted PCA. (A) Variable coordinates, representing the direction and strength of the association between each morphological trait and PC1-PC4; positive and negative values indicate associations with opposite directions of each PC axis. (B) Variable $cos^2$ values, representing the quality of representation of each trait on each PC axis, with higher values indicating that a trait is better represented by that component. (C) Variable contributions, representing the percentage contribution of each trait to the construction of each PC axis, with higher values identifying traits that contribute more strongly to that component. Variables are grouped by morphological category: transparency, size, shape, and complexity.

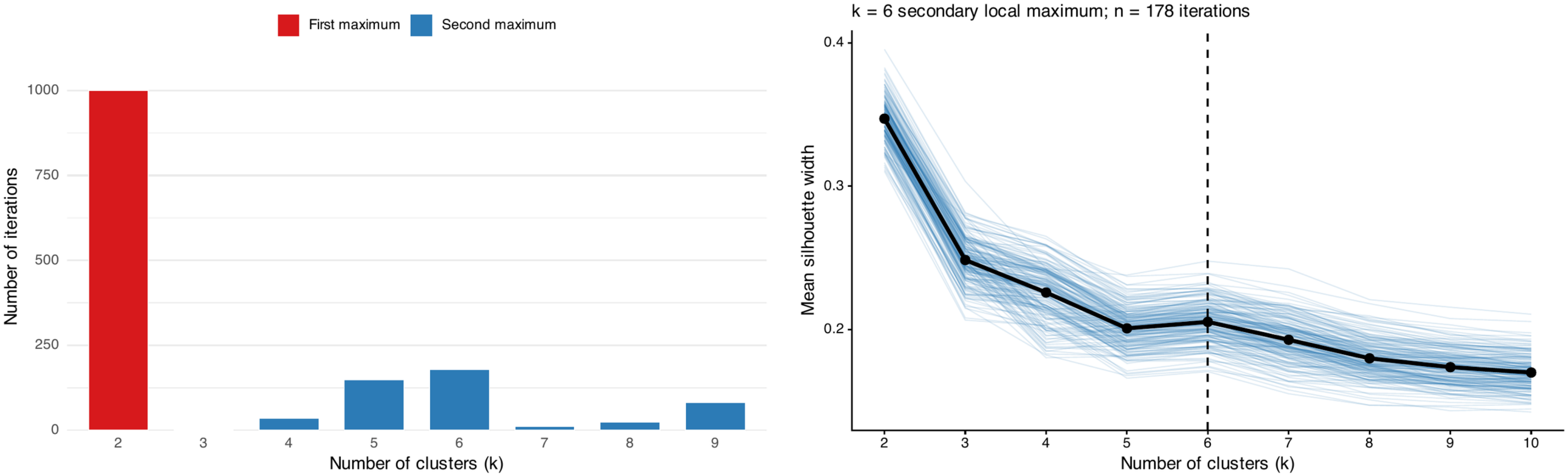


**Supplementary Figure S3.** Selection of the optimal number of morphological clusters. Distribution of local silhouette maxima across 1,000 iterations testing $k$ = 2-10 clusters (left), with colors indicating whether each $k$ represented the first or second local maximum. Mean silhouette width across $k$ for the 178 iterations in which $k = 6$ was identified as the secondary local maximum is shown on the right. Individual iterations are shown in light blue and the mean across iterations in black; the dashed line indicates the selected six-cluster solution ($k = 6$).

**Supplementary Table S3.** Regional variation in mean equivalent spherical diameter (ESD, mm) and transparency among six morphological clusters: LD, large dark; LT, large transparent; MD, medium dark; MT, medium transparent; SD, small dark; and ST, small transparent. Grey rows show cluster means calculated by averaging the available regional means. Regional rows show means for the Subarctic, Transition, and Subtropical regions, together with percentage differences relative to the region indicated in each comparison column.

| Morphological clusters | Average ESD (mm) | Difference ESD to Subarctic | Difference ESD to Transition | Difference ESD to Subtropical | Average Transparency | Difference transparency to Subarctic | Difference transparency to Transition | Difference transparency to Subtropical |
| --- | --- | --- | --- | --- | --- | --- | --- | --- |
| **LD** | 2.15 | | | | 147.38 | | | |
| Subarctic | 2.23 | | 3% | 15% | 149.26 | | 4% | 1% |
| Transition | 2.18 | -2% | | 12% | 144.21 | -3% | | -2% |
| Subtropical | 1.94 | -13% | -11% | | 147.56 | -1% | 2% | |
| **LT** | 1.79 | | | | 193.89 | | | |
| Subarctic | 1.73 | | -11% | 0% | 195.45 | | 3% | 0% |
| Transition | 1.94 | 12% | | 12% | 190.64 | -2% | | -2% |
| Subtropical | 1.73 | 0% | -11% | | 194.68 | 0% | 2% | |
| **MD** | 1.03 | | | | 178.13 | | | |
| Subarctic | 0.75 | | -35% | -27% | 185.05 | | 6% | 3% |
| Transition | 1.15 | 53% | | 11% | 174.27 | -6% | | -3% |
| Subtropical | 1.03 | 38% | -10% | | 179.40 | -3% | 3% | |
| **MT** | 0.50 | | | | 210.99 | | | |
| Subarctic | 0.39 | | -36% | -29% | 214.28 | | 3% | 2% |
| Transition | 0.61 | 56% | | 10% | 207.93 | -3% | | -1% |
| Subtropical | 0.55 | 41% | -9% | | 209.58 | -2% | 1% | |
| **SD** | 0.60 | | | | 181.43 | | | |
| Subarctic | 0.40 | | -50% | -34% | 189.26 | | 10% | 4% |
| Transition | 0.81 | 101% | | 33% | 171.50 | -9% | | -6% |
| Subtropical | 0.61 | 51% | -25% | | 182.13 | -4% | 6% | |
| **ST** | 0.38 | | | | 197.23 | | | |
| Subarctic | NA | | | | NA | | | |
| Transition | 0.38 | | | -3% | 198.68 | | | 2% |
| Subtropical | 0.39 | | 4% | | 194.98 | | -2% | |

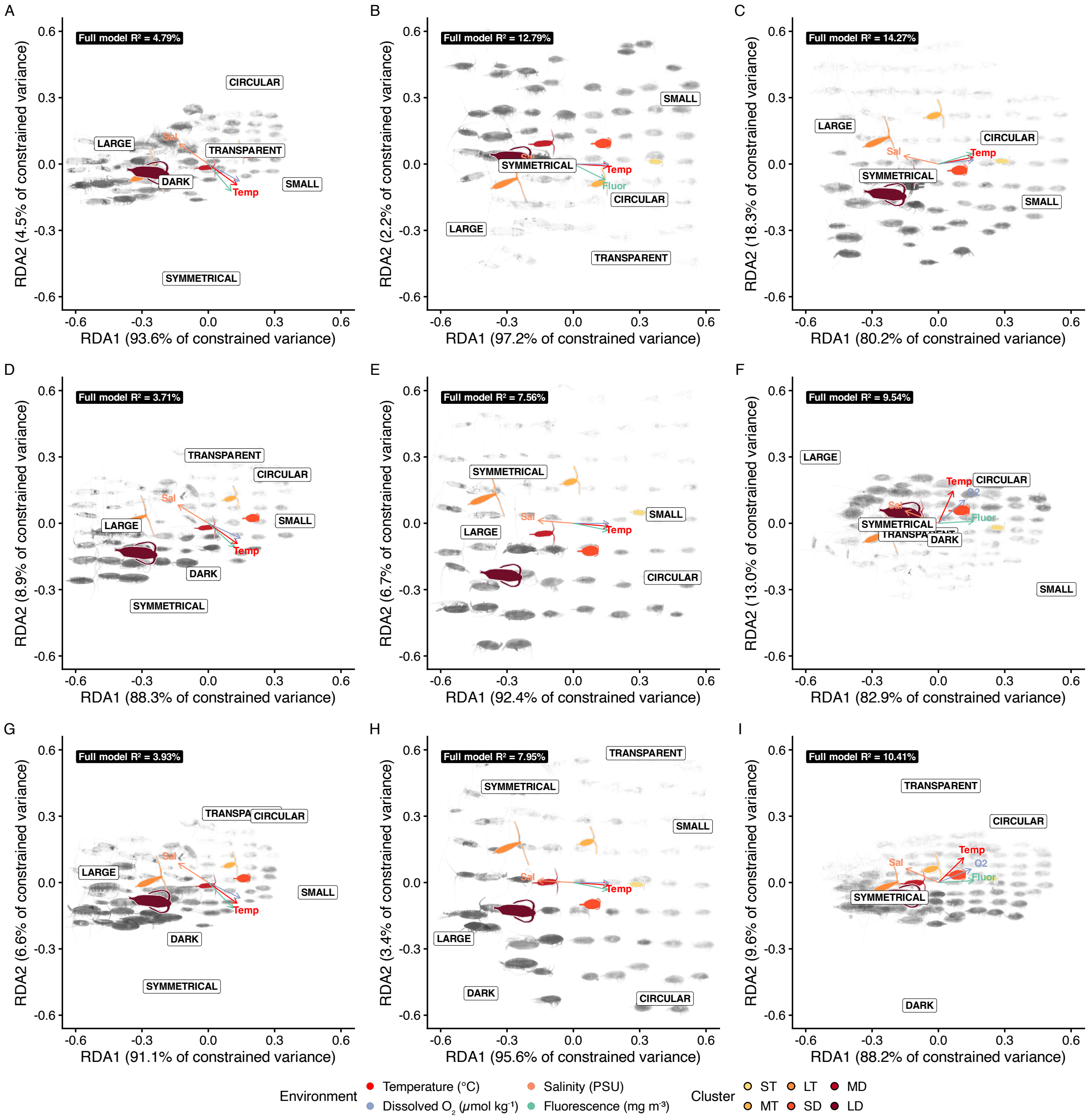


**Supplementary Figure S4.** Redundancy analyses showing relationships between calanoid morphological variation and environmental conditions during the day (A-C), night (D-F), and combined day-night period (G-I). Columns represent the Subarctic (A, D, G), Transition (B, E, H), and Subtropical (C, F, I) regions. Axis labels indicate the percentage of total constrained variance represented by RDA1 and RDA2, while the full-model value indicates the percentage of total morphological variance explained by temperature, salinity, dissolved oxygen, and fluorescence together. Arrows show the direction and strength of the environmental gradients, and colors identify the six morphological clusters.

**Supplementary Table S4.** Daytime morphology-environment associations by morphotype and region. Marginal adjusted $R^2$ represents variation explained by each environmental variable alone; unique adjusted $R^2$ represents its contribution after accounting for the other three predictors. Full-model $R^2$ shows the proportion of morphological variation explained by temperature, salinity, dissolved oxygen, and fluorescence together. Adjusted $R^2$ corrects this estimate for sample size and the number of predictors. F and P values are reported for individual predictors and full models. Temp, temperature; Sal, salinity; O2, dissolved oxygen; Fluor, fluorescence. Morphotypes are ST, small transparent; MT, medium transparent; LT, large transparent; SD, small dark; MD, medium dark; and LD, large dark.

| Region | Cluster | env | adjR2 marginal | adjR2 unique | F | p | full model adjR2 | full model R2 | F overall | p overall |
|---|---|---|---|---|---|---|---|---|---|---|
| Subarctic | SD | Temp | 0.055 | 0.020 | 59.5 | 0.001 | 0.081 | 0.082 | 60.3 | 0.001 |
| Subarctic | SD | Sal | 0.027 | 0.008 | 23.8 | 0.001 | 0.081 | 0.082 | 60.3 | 0.001 |
| Subarctic | SD | O2 | 0.036 | 0.014 | 40.8 | 0.001 | 0.081 | 0.082 | 60.3 | 0.001 |
| Subarctic | SD | Fluor | 0.037 | 0.004 | 13.2 | 0.001 | 0.081 | 0.082 | 60.3 | 0.001 |
| Subarctic | MT | Temp | 0.057 | 0.006 | 14.2 | 0.001 | 0.071 | 0.073 | 39.8 | 0.001 |
| Subarctic | MT | Sal | 0.027 | 0.001 | 4.1 | 0.003 | 0.071 | 0.073 | 39.8 | 0.001 |
| Subarctic | MT | O2 | 0.057 | 0.008 | 18.3 | 0.001 | 0.071 | 0.073 | 39.8 | 0.001 |
| Subarctic | MT | Fluor | 0.037 | 0.001 | 4.1 | 0.004 | 0.071 | 0.073 | 39.8 | 0.001 |
| Subarctic | MD | Temp | 0.040 | 0.004 | 6.0 | 0.001 | 0.081 | 0.084 | 29.9 | 0.001 |
| Subarctic | MD | Sal | 0.017 | 0.000 | 1.7 | 0.128 | 0.081 | 0.084 | 29.9 | 0.001 |
| Subarctic | MD | O2 | 0.063 | 0.033 | 48.4 | 0.001 | 0.081 | 0.084 | 29.9 | 0.001 |
| Subarctic | MD | Fluor | 0.028 | 0.002 | 4.0 | 0.004 | 0.081 | 0.084 | 29.9 | 0.001 |
| Subarctic | LT | Temp | 0.091 | 0.023 | 37.9 | 0.001 | 0.099 | 0.101 | 40.3 | 0.001 |
| Subarctic | LT | Sal | 0.035 | 0.003 | 5.9 | 0.003 | 0.099 | 0.101 | 40.3 | 0.001 |
| Subarctic | LT | O2 | 0.061 | 0.004 | 6.9 | 0.001 | 0.099 | 0.101 | 40.3 | 0.001 |
| Subarctic | LT | Fluor | 0.054 | 0.001 | 2.6 | 0.060 | 0.099 | 0.101 | 40.3 | 0.001 |
| Subarctic | LD | Temp | 0.060 | 0.001 | 4.5 | 0.004 | 0.077 | 0.078 | 46.5 | 0.001 |
| Subarctic | LD | Sal | 0.042 | 0.006 | 15.4 | 0.001 | 0.077 | 0.078 | 46.5 | 0.001 |
| Subarctic | LD | O2 | 0.039 | 0.004 | 9.6 | 0.001 | 0.077 | 0.078 | 46.5 | 0.001 |
| Subarctic | LD | Fluor | 0.060 | 0.011 | 27.9 | 0.001 | 0.077 | 0.078 | 46.5 | 0.001 |
| Transition | ST | Temp | 0.107 | 0.008 | 50.0 | 0.001 | 0.216 | 0.217 | 319.8 | 0.001 |
| Transition | ST | Sal | 0.147 | 0.090 | 531.1 | 0.001 | 0.216 | 0.217 | 319.8 | 0.001 |
| Transition | ST | O2 | 0.083 | 0.063 | 370.0 | 0.001 | 0.216 | 0.217 | 319.8 | 0.001 |
| Transition | ST | Fluor | 0.016 | 0.027 | 161.5 | 0.001 | 0.216 | 0.217 | 319.8 | 0.001 |
| Transition | SD | Temp | 0.044 | 0.002 | 5.7 | 0.001 | 0.107 | 0.109 | 53.2 | 0.001 |
| Transition | SD | Sal | 0.059 | 0.039 | 77.3 | 0.001 | 0.107 | 0.109 | 53.2 | 0.001 |
| Transition | SD | O2 | 0.049 | 0.046 | 90.3 | 0.001 | 0.107 | 0.109 | 53.2 | 0.001 |
| Transition | SD | Fluor | 0.008 | 0.008 | 17.5 | 0.001 | 0.107 | 0.109 | 53.2 | 0.001 |
| Transition | MT | Temp | 0.040 | 0.001 | 1.8 | 0.106 | 0.090 | 0.093 | 29.1 | 0.001 |
| Transition | MT | Sal | 0.044 | 0.031 | 39.3 | 0.001 | 0.090 | 0.093 | 29.1 | 0.001 |
| Transition | MT | O2 | 0.034 | 0.044 | 55.5 | 0.001 | 0.090 | 0.093 | 29.1 | 0.001 |
| Transition | MT | Fluor | 0.009 | 0.004 | 5.7 | 0.003 | 0.090 | 0.093 | 29.1 | 0.001 |
| Transition | MD | Temp | 0.042 | 0.005 | 16.5 | 0.001 | 0.075 | 0.076 | 61.0 | 0.001 |
| Transition | MD | Sal | 0.052 | 0.005 | 18.2 | 0.001 | 0.075 | 0.076 | 61.0 | 0.001 |
| Transition | MD | O2 | 0.056 | 0.017 | 56.7 | 0.001 | 0.075 | 0.076 | 61.0 | 0.001 |
| Transition | MD | Fluor | 0.004 | 0.000 | 1.1 | 0.255 | 0.075 | 0.076 | 61.0 | 0.001 |
| Transition | LT | Temp | 0.038 | 0.095 | 140.7 | 0.001 | 0.189 | 0.191 | 70.3 | 0.001 |
| Transition | LT | Sal | 0.010 | 0.063 | 92.7 | 0.001 | 0.189 | 0.191 | 70.3 | 0.001 |
| Transition | LT | O2 | 0.014 | 0.014 | 20.9 | 0.001 | 0.189 | 0.191 | 70.3 | 0.001 |
| Transition | LT | Fluor | 0.052 | 0.042 | 62.2 | 0.001 | 0.189 | 0.191 | 70.3 | 0.001 |
| Transition | LD | Temp | 0.006 | 0.113 | 201.2 | 0.001 | 0.257 | 0.260 | 115.2 | 0.001 |
| Transition | LD | Sal | 0.070 | 0.050 | 90.4 | 0.001 | 0.257 | 0.260 | 115.2 | 0.001 |
| Transition | LD | O2 | 0.085 | 0.008 | 14.7 | 0.001 | 0.257 | 0.260 | 115.2 | 0.001 |
| Transition | LD | Fluor | 0.009 | 0.024 | 43.8 | 0.001 | 0.257 | 0.260 | 115.2 | 0.001 |
| Subtropical | ST | Temp | 0.007 | 0.002 | 8.7 | 0.001 | 0.043 | 0.044 | 42.3 | 0.001 |
| Subtropical | ST | Sal | 0.014 | 0.001 | 3.9 | 0.008 | 0.043 | 0.044 | 42.3 | 0.001 |
| Subtropical | ST | O2 | 0.021 | 0.010 | 38.4 | 0.001 | 0.043 | 0.044 | 42.3 | 0.001 |
| Subtropical | ST | Fluor | 0.014 | 0.008 | 32.9 | 0.001 | 0.043 | 0.044 | 42.3 | 0.001 |
| Subtropical | SD | Temp | 0.033 | 0.006 | 13.9 | 0.001 | 0.135 | 0.137 | 72.0 | 0.001 |

| Region | Cluster | env | adjR2 marginal | adjR2 unique | F | p | full model adjR2 | full model R2 | F overall | p overall |
|---|---|---|---|---|---|---|---|---|---|---|
| Subtropical | SD | Sal | 0.038 | 0.077 | 162.4 | 0.001 | 0.135 | 0.137 | 72.0 | 0.001 |
| Subtropical | SD | O2 | 0.043 | 0.035 | 74.8 | 0.001 | 0.135 | 0.137 | 72.0 | 0.001 |
| Subtropical | SD | Fluor | 0.011 | 0.009 | 19.2 | 0.001 | 0.135 | 0.137 | 72.0 | 0.001 |
| Subtropical | MT | Temp | 0.051 | 0.014 | 25.8 | 0.001 | 0.138 | 0.140 | 62.2 | 0.001 |
| Subtropical | MT | Sal | 0.050 | 0.070 | 124.8 | 0.001 | 0.138 | 0.140 | 62.2 | 0.001 |
| Subtropical | MT | O2 | 0.061 | 0.034 | 61.4 | 0.001 | 0.138 | 0.140 | 62.2 | 0.001 |
| Subtropical | MT | Fluor | 0.020 | 0.002 | 5.4 | 0.001 | 0.138 | 0.140 | 62.2 | 0.001 |
| Subtropical | MD | Temp | 0.021 | 0.011 | 30.9 | 0.001 | 0.101 | 0.103 | 70.0 | 0.001 |
| Subtropical | MD | Sal | 0.012 | 0.067 | 184.9 | 0.001 | 0.101 | 0.103 | 70.0 | 0.001 |
| Subtropical | MD | O2 | 0.018 | 0.043 | 117.5 | 0.001 | 0.101 | 0.103 | 70.0 | 0.001 |
| Subtropical | MD | Fluor | 0.010 | 0.006 | 16.4 | 0.001 | 0.101 | 0.103 | 70.0 | 0.001 |
| Subtropical | LT | Temp | 0.054 | 0.003 | 4.9 | 0.008 | 0.079 | 0.082 | 25.1 | 0.001 |
| Subtropical | LT | Sal | 0.007 | 0.023 | 29.1 | 0.001 | 0.079 | 0.082 | 25.1 | 0.001 |
| Subtropical | LT | O2 | 0.041 | 0.017 | 22.3 | 0.001 | 0.079 | 0.082 | 25.1 | 0.001 |
| Subtropical | LT | Fluor | 0.016 | 0.006 | 8.4 | 0.001 | 0.079 | 0.082 | 25.1 | 0.001 |
| Subtropical | LD | Temp | 0.031 | 0.001 | 1.7 | 0.112 | 0.070 | 0.074 | 16.3 | 0.001 |
| Subtropical | LD | Sal | 0.007 | 0.019 | 17.5 | 0.001 | 0.070 | 0.074 | 16.3 | 0.001 |
| Subtropical | LD | O2 | 0.014 | 0.005 | 5.6 | 0.004 | 0.070 | 0.074 | 16.3 | 0.001 |
| Subtropical | LD | Fluor | 0.004 | 0.003 | 3.3 | 0.020 | 0.070 | 0.074 | 16.3 | 0.001 |
